# Reproductive mode predicts generational dispersal distances and local effective population sizes in corals

**DOI:** 10.64898/2026.12.02.770094

**Authors:** K.E. Prata, E.D. Crandall, J.P. Gilmour, E.A. Treml, C. Riginos

## Abstract

Quantifying coral dispersal distances and effective population sizes is essential for predicting population persistence, recovery, adaptive capacity, and range shifts in the world’s declining coral reefs. Using 32 genetic and genomic datasets across major reef regions, we estimated per-generation dispersal distances (*σ*) and local effective population sizes (*N_n_*) for diverse coral taxa and evaluated their association with reproductive traits. Bayesian phylogenetic models found reproductive mode to be a dominant predictor. Brooding species dispersed over metre scales (95% CI: 4.4 – 501 m) and exhibited small *N_n_* (95% CI: 12 – 372 individuals), whereas broadcast spawners dispersed kilometres (95% CI: 1.7 – 62 km) and had larger *N_n_* (95% CI: 112 – 4,307 individuals). The two parameters, *σ* and *N_n_*, were positively correlated (R^2^ = 21%). Because dispersal distance and local population size shape ecological and evolutionary connectivity, incorporating appropriate values in eco-evolutionary models, will strengthen predictions of population resilience under climate change.

## 1. Introduction

Coral reefs are among the world’s most imperilled ecosystems, under severe and accelerating threat from climate change, pollution, over-exploitation, pests and disease (Andrello et al., 2022; De’ath et al., 2012; Hughes et al., 2017; Mumby & Steneck, 2008; Cooley et al., 2023; Pinheiro et al., 2023). While global reductions in greenhouse gas emissions are critical for long-term reef persistence, policy makers and managers can also promote reef resilience and recovery through focused actions including reducing local stressors and supporting restoration (Bay et al., 2023; Knowlton et al., 2021). However, for many coral species, key demographic parameters remain poorly quantified, limiting our ability to anticipate responses to management interventions and environmental change.

Marine protected areas (MPAs) are a central tool for reducing local stressors. No-take fishing zones, for example, can increase herbivory, reduce macroalgae competition and thereby retain or increase abundances and diversity of corals and fishes within (Hughes et al., 2010; Mumby & Harborne, 2010) and adjacent to protected areas (via larval export, Harrison et al., 2012). Yet the geographic reach of any local management action depends critically on dispersal connections and species abundances (of fishes and corals) within and outside of protected areas (Gaines et al., 2010; Hughes et al., 2010). In a warming climate, conservation strategies may also prioritise protecting climate refugia or populations adapted to higher temperatures with the expectation that these populations reseed or provide temperature-adapted alleles to other reefs through dispersal (Forrest et al., 2024; Matz et al., 2020; Mumby et al., 2011; Pidd et al., 2025). Concurrently, restoration efforts are expanding globally and show promise at local scales (Lange et al., 2024; Vida et al., 2024), but there is considerable debate whether restoration benefits can be geographically-extensive (Hughes et al., 2023) and whether human-assisted gene flow is necessary to enhance adaptation rate (Baker et al., 2025; DeFilippo et al., 2022). Such decisions would be better supported if we had sufficient knowledge on species dispersal capabilities and their local genetic diversity reserves (i.e., adaptability).

Here, we focus on two key parameters that underpin effective coral conservation and restoration: per generation dispersal distance (*σ*) and genetic effective population size (*N_e_*) (Andrello et al., 2023; Gaines et al., 2010; Hare et al., 2011; Krueck et al., 2017; Mumby et al., 2011; Nielsen et al., 2023; Riginos & Beger, 2022; Waples, 2022). Together, these parameters define the spatial scale for both population replenishment and adaptive gene flow and are critical inputs for predictive models forecasting reef conditions with and without specific management actions (Condie et al., 2021; DeFilippo et al., 2022; Matz et al., 2020). Despite their importance, empirical estimates remain scarce and inconsistently estimated.

Dispersal determines the distances and rates at which offspring move from their parents and therefore shapes both ecological connectivity, which supports population replenishment, and evolutionary connectivity, which enables adaptive gene flow through rare long-distance dispersal events. For corals, dispersal occurs via gametes and small motile larvae that, so far, cannot be directly tracked. Consequently, dispersal is often estimated from biophysical models that couple larval traits with ocean circulation (Grimaldi et al., 2024; Swearer et al., 2019). While these models provide detailed predictions of *potential* dispersal to the point of settlement, they are limited by knowledge of life history (e.g., mortality across life stages). In contrast, genetic approaches have the advantage of indirectly estimating *realised* dispersal, capturing survival and reproduction among populations of adult corals across past generations.

One promising genetic approach for estimating recent realised dispersal (across 10 – 15 generations) is based on the Isolation-by-Distance (IbD) model, where genetic similarity decays continuously with geographic distance (Rousset, 1997; Wright, 1943). The slope of this relationship can be used to infer σ, the standard deviation of a parent-offspring dispersal kernel. This parameter captures the spatial spread of gene flow and can be translated into biologically meaningful metrics of connectivity across spatial scales when assuming a dispersal function and approximate landscape homogeneity. Importantly, *σ* aligns with theoretical expectations that multigenerational dispersal contributes to the effectiveness of marine reserves (Gaines et al., 2010). IbD-derived estimates of *σ* closely align with parentage estimates in marine fishes (Naaykens & D’Aloia, 2022; Pinsky et al., 2017) and have been estimated for a few coral genomic datasets (Hernández-Agreda et al., 2024; Meziere et al., 2025; Prata et al., 2024), revealing variation over several orders of magnitude. Identifying the drivers of this variation, particularly whether life-history traits can predict dispersal, could substantially improve spatial conservation planning and eco-evolutionary forecasts (Pinsky et al., 2023).

Effective population size (*N_e_*) is a complementary parameter that determines the retention of genetic diversity and is central to conservation genetics (Hare et al., 2011; Waples, 2022). Estimators of *N_e_* are inherently scale-dependent and refer to different spatio-temporal contexts, from long-term coalescent estimates across the range of a species to local, contemporary estimates. Contemporary *N_e_* reflects the contributing genes from the previous generation within a sampled area (Crow, 1954; Waples, 2022). When estimated within a spatial extent corresponding to the genetic neighbourhood (a circle with radius 2*σ*), linkage disequilibrium methods provide estimates of the neighbourhood effective population size (Neel et al., 2013; Wright, 1943). Here, we refer to this as *N_n_* following Nunney (2016) to distinguish it from a contemporary metapopulation-scale *N_e_*. *N_n_* provides a measure of local genetic diversity, making it particularly relevant for conservation and restoration. For example, *N_n_* can inform the number of effective individuals required for reseeding efforts to maintain genetic diversity, while *σ* informs the spatial scale over which this restoration or protection would affect (Palumbi, 2004).

Although empirical estimates of *σ* and *N_n_* are limited, coral reproductive traits may be useful predictors. Corals primarily reproduce via broadcast spawning or brooding (Baird et al., 2009; Harrison, 2011; Harrison & Wallace, 1990). Broadcast spawners release gametes into the water column, producing small larvae with pre-competency periods from two to six days (Randall et al., 2024) and upper competency periods of weeks constrained by *in situ* hydrodynamics and mortality (Gilmour et al., 2009). In contrast, brooders release well-developed larvae that can achieve pre-competency within hours (Goodbody-Gringley & de Putron, 2016; Harrison, 2011) thus are likely to disperse smaller distances than broadcasters. Spatially paired genomic comparisons between spawners and brooders show less geographic differentiation for the spawners, consistent with greater dispersal distances for spawners (Afiq Rosli et al., 2024; Bongaerts et al., 2017; Meziere et al., 2025; van Der Ven et al., 2021). The seven previous evaluations of *σ* are also consistent with brooders dispersing less than broadcast spawners (Costantini et al., 2007; Gazulla et al., 2021; Gorospe & Karl, 2015; Hernandez-Agreda et al., 2017; Japaud et al., 2019; Meziere et al., 2025; Prata et al., 2024). Within spawners, egg size variation can further influence dispersal through reduced pre-competency periods for small larvae produced from small eggs (Randall et al., 2024). Across diverse animal taxonomic groups, egg size and fecundity are correlated with genetic diversity, as *r*-strategists (many small eggs) have higher genetic diversity than k-strategists (few large eggs) (Ellegren & Galtier, 2016). It could be assumed that species with higher dispersal capacity also maintain larger *N_e_* or *N_n_* in a spatially structured population. Corals additionally vary in sexual mode, being gonochoric, hermaphroditic or mixed of both regardless of their reproductive mode (Baird et al., 2009; Harrison, 2011; Harrison & Wallace, 1990), which could influence effective population size and dispersal potential as gonochoric species are more likely to be limited by density-dependent fertilisation and Allee effects (Ricardo et al., 2025). Comparative analyses can resolve which reproductive attributes most strongly affect dispersal distance and effective population size.

In this study we follow a macrogenetic approach, reanalysing published coral genetic and genomic datasets to: (1) estimate dispersal distance (*σ*) and neighbourhood effective population size (*N_n_*) across global coral species; (2) test whether reproductive traits predict variation in *σ* and *N_n_*; 3) evaluate the relationship between *σ* and *N_n_* and; 4) illustrate the consequences of variation in *σ* and *N_n_* for conservation and restoration. By providing spatially implicit, empirically grounded estimates of dispersal and effective population size, this work aims to provide useful population genetic parameters for applied coral reef management.

## 2. Methods

### 2.1 Literature search and dataset preparation

To identify coral population genetic and genomic studies suitable for Isolation-by-Distance (IbD) analyses, a structured literature search was conducted on the 6th of December 2022 using the Web of Science. We additionally added genomic datasets identified from Riginos et al. (2024) and three opportunistically collected datasets. Datasets were retained if they met the following criteria: (i) within Octocorallia or Hexacorallia, ii) ≥5 microsatellite loci or a SNP dataset (RRS, SNP-panel, or WGS), iii) individual-level spatial coordinates for microsatellite and SNP-panel datasets and individual- or population-level spatial coordinates for genomic datasets, v) ≥ 3 sampling locations for population-level datasets and v) available called variant files (e.g., VCF, GENEPOP). After filtering for missing data and physical linkage, 25 studies representing 32 species datasets were retained with geographic representation from the Atlantic, Mediterranean, Indian, and Pacific Ocean basins (Supplementary Material, ST1).

All datasets were screened for clones and genetically divergent sympatric groups, which can bias IbD analyses by inflating genetic similarity at short distances or by producing unexpected patterns at all distances (both high relatedness at far distances and low relatedness at short distances) respectively. Clones, representing asexual propagation, were identified via high pairwise relatedness and spatial proximity and reduced to one representative per clonal group. While clonality naturally shapes genetic structure (Meirmans, 2025), our focus was on sexually-produced dispersal. We refer to genetically divergent sympatric groups as *taxa* which could represent cryptic, unidentified or unnamed species. These taxa were either previously identified by authors or presently re-identified using PCA-clustering supported by group number assignment from original authors. Because taxa represent groups with some reproductive isolation (Riginos et al., 2024), analysing them independently ensures that analyses are conducted with freely mating populations at relevant spatial scales.

### 2.2 A pipeline to estimate dispersal distances (*σ*)

Dispersal distances (*σ*, the per-generation standard deviation of a parent-offspring dispersal kernel) were estimated following the Isolation-by-Distance (IbD) model framework (Malécot, 1948; Wright, 1943, 1946) which links the spatial decay of genetic relatedness with local effective density (*D_e_*). To consistently apply the IbD framework across numerous studies with varying sampling regimes and species with varying dispersal capacity, we developed a pipeline based on theory in estimating using IbD regressions (Hardy & Vekemans, 1999; Rousset, 1997; Smouse & Peakall, 1999; Vekemans & Hardy, 2004) and theory in estimating local effective population size and density (Barton et al., 2002; Neel et al., 2013; Waples, 2022; Waples & Do, 2008) that provides consistency across datasets. The spatial scale used for parameter estimation is often overlooked when extracting genetic metrics. However, the spatial scale of sampling fundamentally influences the IbD slope and *D_e_* estimation, because different spatial distances reflect different temporal scales of when genes coalesced (Bradburd & Ralph, 2019; Hancock et al., 2024). For example, to look at contemporary dynamics of recent drift and dispersal, shorter spatial scales are needed than for looking at historical processes.

Implemented in our pipeline (see Supplementary Materials for full descriptions) are four core calculations that were undertaken for each dataset using multiple spatial scales in order to find the most appropriate spatial distance scale for IbD slope and *D_e_* estimation (Figure 1): 1) determine the habitat dimensionality of the sample sites (1D linear vs 2D areal), where the IbD regression is performed with log-transformed spatial distances if the habitat is 2D and no transformation if 1D, 2) estimate IbD slopes (*Sp*; Vekemans & Hardy, 2004), describing the rate of kinship decline with distance, 3) estimate effective population densities (*D_e_*), derived from contemporary *N_e_* estimates and the spatial extent of the population (divided by area if 2D or length if 1D), and 4) *σ*, calculated by pairing all *Sp* and *D_e_* estimates (*σ* = √(1/(4π*D_e_Sp*)); for 2D habitat and *σ* = 1/(2√(π)*D_e_Sp*); for 1D habitat), thereby producing multiple *σ* estimates per dataset, as each *Sp* and *D_e_* estimate comes from a different spatial scale. To find appropriate *σ* values from the resultant *σ* estimates, two equilibrium criteria were then applied to select estimates from ideal spatial scales: i) the regression scale for *Sp* had to fall between minimum *σ* and maximum 10*σ* to 50*σ* (Hardy & Vekemans, 1999), and ii) the spatial scale used to calculate *D_e_* had to approximate the neighbourhood scale (4π*σ*^2^ in 2D and 2√π*σ* in 1D) (Neel et al., 2013). When *N_e_* is measured at this scale it is equivalent to the neighbourhood value *N_n_*, thus *N_n_* is used hereafter when referring to the final estimated value. Estimates meeting both criteria were classified as “gold equilibrium” and those meeting only the regression scale (i) criterion as “silver equilibrium.”

**Figure 1.**
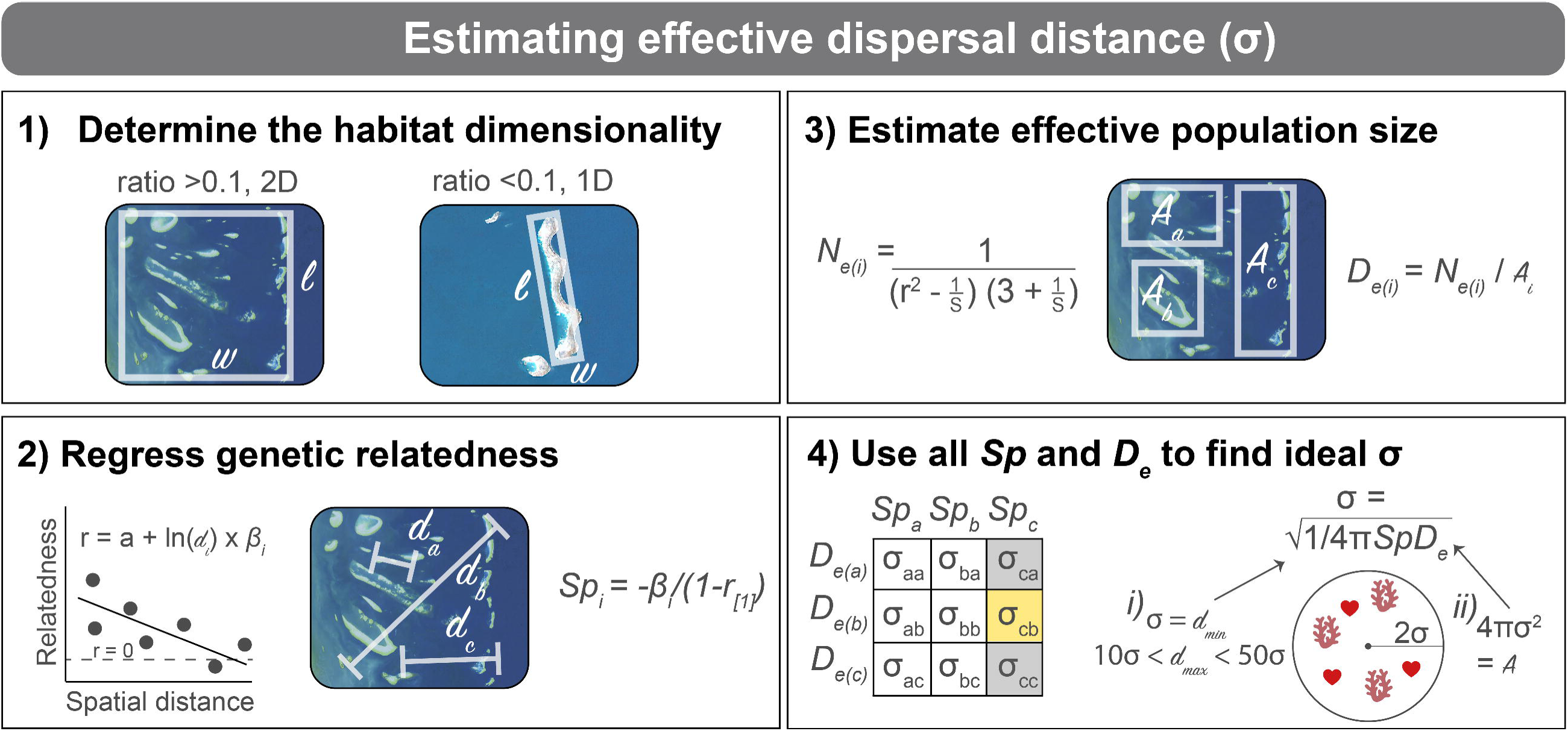
Schematic of the pipeline used to estimate σ. The pipeline involved estimating parameters from multiple spatial scales, 1) selecting appropriate habitat dimensions for 1D or 2D isolation-by-distance analysis given the habitat that the samples were collected from, 2) choosing valid IbD slopes (Sp) from a range of spatial scales, 3) choosing valid D_e_ estimates from a range of spatial scales, and 4) using all pairwise combinations of Sp and D_e_ to then select σ estimates that fit the i) regression distance and ii) population spatial extent ‘equilibrium scales’. If only i) is met the estimate is deemed as a silver estimate and if both conditions met as gold.

### 2.3 Selecting spatial scales and habitat dimensions

To estimate *Sp* and *D_e_* across many spatial scales (following Figure 1), we first partitioned the datasets into roughly five equal parts per magnitude of geographic distance present in the datasets (10^−2^, 10^−1^, 10^0^, 10^1^, 10^2^, 10^3^ … 10^n^ metres), which, we refer to as distance intervals. For the *Sp* (IbD slope) estimates, these distance intervals represent the maximum regression distance (with the minimum regression distance selected at 0.1 of the maximum distance). For the *D_e_* estimates, each distance interval sets the maximum grouping distance for hierarchical spatial clustering of individuals, thus using each distance interval we calculate *N_e_* within groups of individuals with pairwise distances among each other less than the distance interval, which we refer to as windows. The last window for each dataset captures the entire sampling extent (see Supplementary Materials Section 2).

Habitat geometry was classified based on the width-to-area ratio of the sampled habitat in each distance interval (≤0.1 = 1D, >0.1 = 2D; Rousset, 1997). In distance intervals with multiple separated habitats, any 2D area resulted in an overall 2D classification. Most habitats were 2D, and linear (1D) habitats occurred only for narrow transects or large-scale sampling.

### 2.4 Isolation-by-Distance slope (*Sp*)

IbD slopes were estimated using SPAGeDi v1.3 (Hardy & Vekemans, 2002) across the distance intervals to capture the decay from related to unrelated individuals (r > 0 to r ≤ 0) using Loiselle’s kinship as the genetic metric. The relationship was determined to be statistically significant if the jack-knifed 95% confidence intervals for the slope did not overlap 0. The slope of IbD was converted to *Sp* by adjustment of the first distance interval see eq. 2 in Supplementary Materials.

### 2.5 Effective population size (*N_n_*) and density (*D_e_*)

Local effective population size *N_n_* was estimated to capture the strength of local genetic drift and used to estimate *D_e_* (*N_n_* divided by the spatial extent of the population) for estimation of *σ*. An expanding-window approach grouped individuals from small to large scales using the predetermined distance intervals to create these windows, where at each window *N_e_* mixed-cohort estimates were calculated using NeEstimator v2 (Do et al., 2014; Waples & Do, 2008). *F_IS_* was also calculated for each group at each window where windows showing elevated *F_IS_* at increasing window size due to population structure (Wahlund effect) were excluded where possible (Neel et al., 2013). The spatial extent for *D_e_* estimation included uninhabited gaps (e.g., ocean between reefs) to approximate dispersal across fragmented habitats (Barton et al., 2002; Pinsky et al., 2017).

### 2.6 Dispersal distance (*σ*)

*σ* was calculated by pairing all equilibrium *Sp* and *D_e_* estimates determined by condition i) the IbD regression had to be between minimum distance *σ* and maximum distance 10*σ*-50*σ* and condition ii) effective density had to be measured at the neighbourhood area 4π*σ*^2^ for 2D habitat and 2√π*σ* (see Figure 1). Multiple valid combinations were retained to capture the full uncertainty. Uncertainty in *N_n_* and *Sp* was incorporated through resampling distributions: *N_n_* with a γ distribution, and *Sp* with a log-normal distribution to prevent negative or zero estimates. The resulting joint distributions generated final error estimates for *σ* across species (Figure 2).

**Figure 2.**
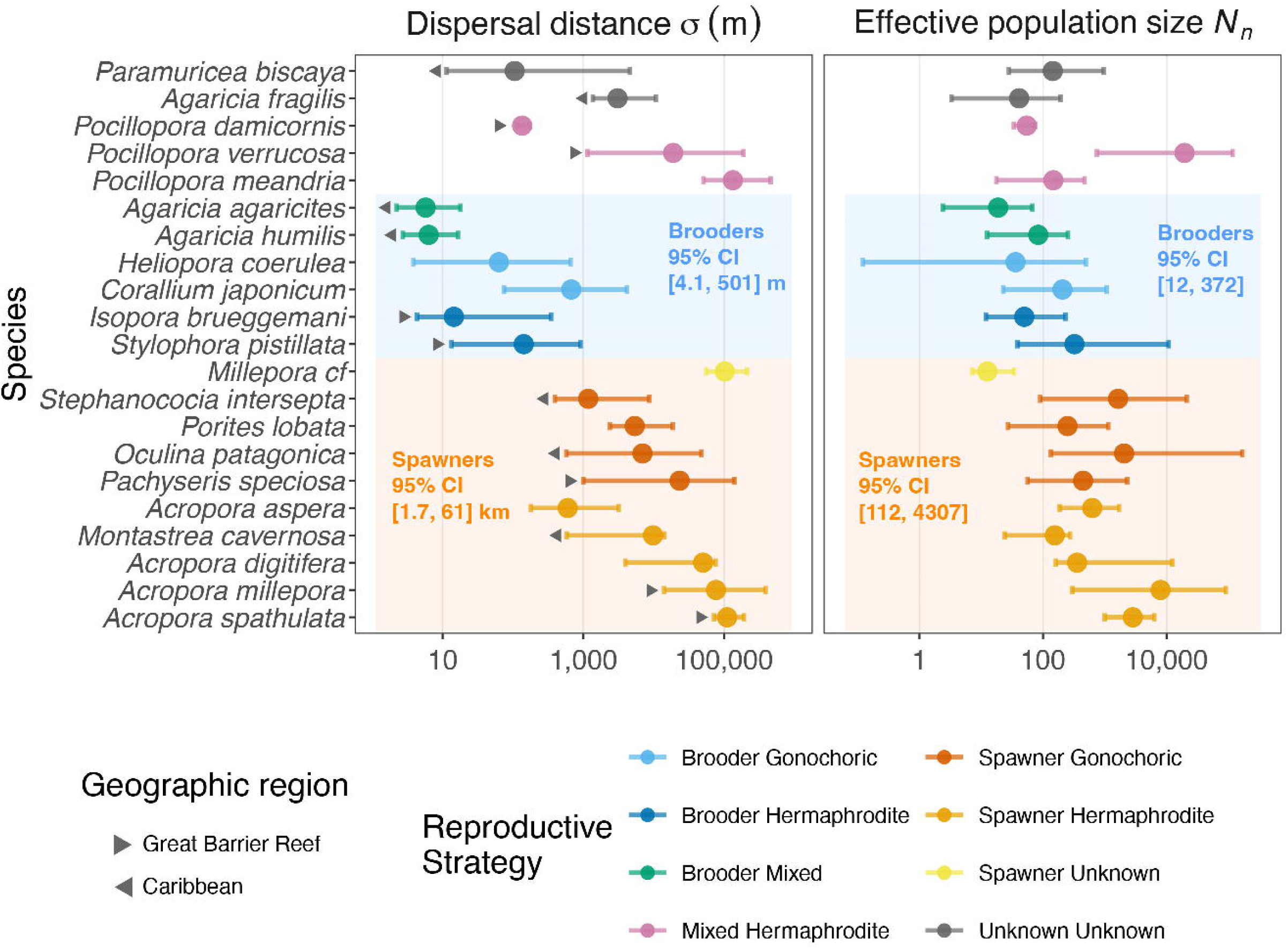
Variation in dispersal distance (σ) and local effective population size (N_n_) amongst corals with different reproductive modes and sexual systems, spanning different habitats and geographic regions. X-axis for both dispersal distance (σ) and local effective population size (N_n_) are on a log-scale.

### 2.7 Bayesian phylogenetic mixed-effect models

We tested the effect of reproductive traits on *σ* and *N_n_*, and of *N_n_* on *σ*, using Bayesian phylogenetic mixed-effect models. All models were performed using the ‘brms’ R package (Bürkner, 2017) accounting for phylogenetic heritability using a covariance matrix as a random effect created from a phylogeny generated using the Open Tree of Life (Hinchliff et al., 2015). Reproductive trait data were collected from multiple sources (Supplementary Material ST2) including reproductive mode (brooder, spawner, or mixed), sexual mode (hermaphroditic or gonochoric) and egg size for spawners (length in micro metres). The two reproductive traits were used as predictors on *σ* and *N_n_* separately and as interactive effects. *N_n_* was used as a predictor on *σ* and the effect of egg size within the spawning reproductive mode was further quantified in separate models (see full model details in Supplementary Material, ST3). Numeric variables: egg size, *σ* and *N_n_* were all log-transformed to create normal distributions. Predictor variables were deemed statistically significant if their credible intervals did not span 0.

### 2.8 Extrapolating connectivity across ocean regions

We chose representative species of brooders and broadcasters to extrapolate potential dispersal across reefs. Median *σ* estimates were input into a Laplacian dispersal kernel and the 0.5 and 0.9 quantiles of the distribution were used to visualise ecological and evolutionary connectivity and isolation using spatial networks across reef extent on the Great Barrier Reef (Allen Coral Atlas, 2022).

## 3. Results

### 3.1 Variation in dispersal distance (*σ*) and local effective population size (*N_n_*)

Our workflow produced *σ* estimates for 29 of 32 species datasets and 29 of 72 taxa datasets (See Supplementary Material, ST3). Representatives for each nominal species (n = 21) yielded *σ* spanning ∼2 m to 130 km and *N_n_* ranging from <100 to > 10^4^ individuals (Figure 2). Out of the taxa datasets, 22 were in gold equilibrium (met both spatial scale criteria) and 7 in silver equilibrium (met only the regression scale criterion) (Supplementary Material, ST3).

### 3.2 Reproductive mode predicts *σ* and *N_n_*

To test whether reproductive traits can predict variation within *σ* and *N_n_*, we collected information on two traits for each species (reproductive mode and sexual mode) and egg size information only for broadcast spawners (Supplementary Material, ST2) and input them as predictors in Bayesian Phylogenetic mixed effect models.

Results from the Bayesian phylogenetic mixed effect models show spawning species disperse much further than brooders (posterior mean log scale = 3.69, 95% CI = 2.95 – 7.55) (Figure 2, Supplementary Material ST5, SF16). Additionally, spawning species had far higher *N_n_* than brooders (posterior mean log scale = 2.35, 95% CI =0.88 – 3.77) (Figure 2). Sexual mode was not a significant predictor for *σ* or *N_n_* (Supplementary Material, ST5) and egg size was not a good predictor for *σ* in spawners (Supplementary Material, ST5, SF17).

Despite *D_e_* estimation relying on *N_n_*, the two measures were uncorrelated, reflecting the strong influence of the spatial extent in density estimation on *σ* estimation. Therefore, we explored whether *N_n_* could predict variation in *σ*. *N_n_* was positively correlated with *σ* explaining ∼21% of the variation (Figure 3).

**Figure 3.**
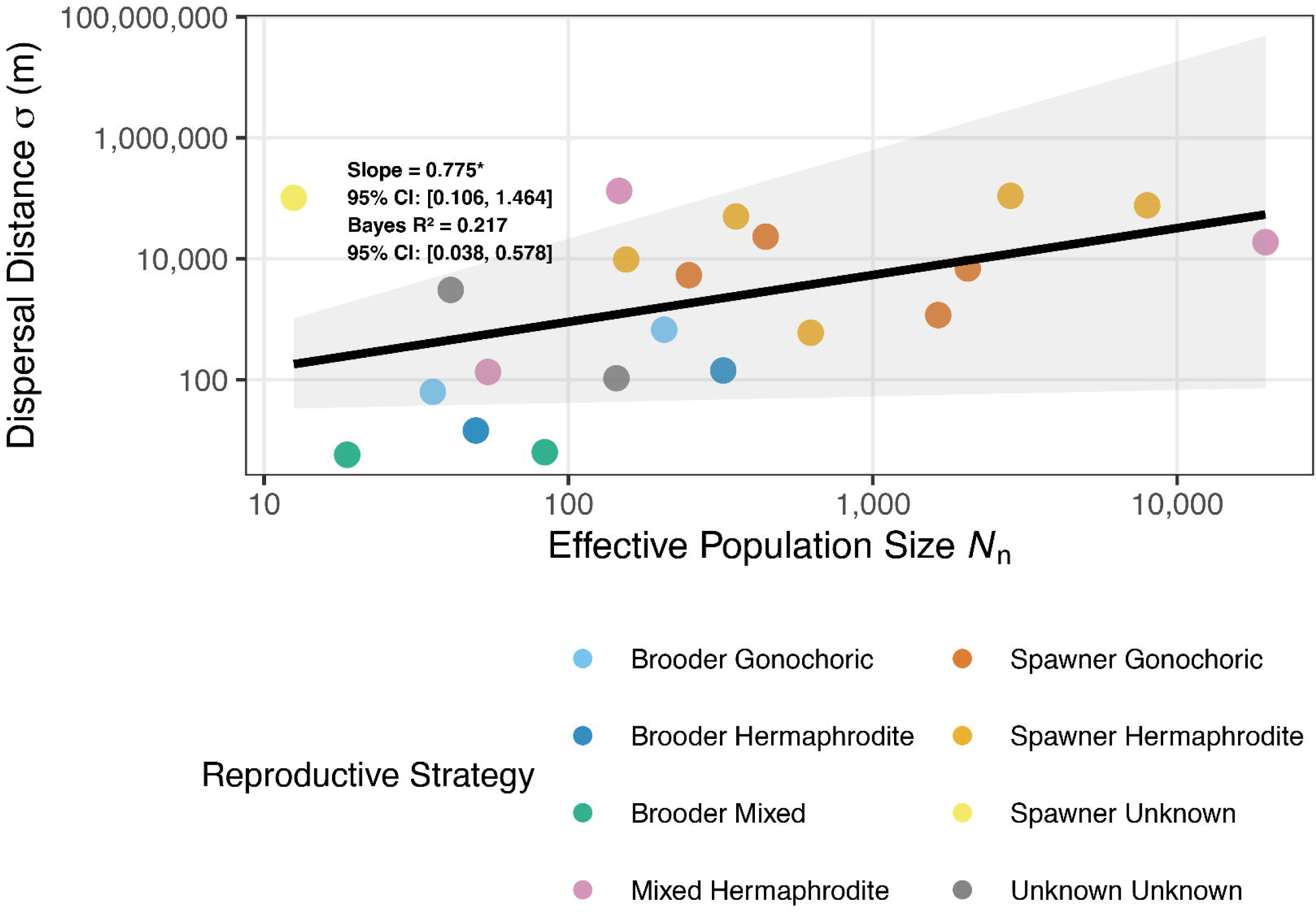
Positive linear relationship amongst log scale dispersal distance (σ) and log scale local effective population (N_n_) in corals.

In all models we used phylogenetic relatedness as a covariate to examine the influence of phylogenetic heritability on the trait relationships, defined as the proportion of variance of trait variation explained by the phylogeny (Housworth et al., 2004). Phylogenetic heritability (h^2^phylo) had a low effect on reproductive mode as a predictor of local effective population size (h^2^phylo = 0.128) and of the effect of local population size on dispersal distance (h^2^phylo = 0.108). A low moderate effect was seen on reproductive mode as a predictor of dispersal distance (h^2^phylo = 0.272) (Supplementary Material ST5).

### 3.3 Extrapolating connectivity

Extrapolated from the dispersal distance results, maps illustrate likely ecological and evolutionary connectivity for brooders and broadcast spawners across the Great Barrier Reef (Figure 4). Brooder ecological connectivity is highly restricted and evolutionary connectivity segmented however spawner connectivity across both scales is highly connected.

**Figure 4.**
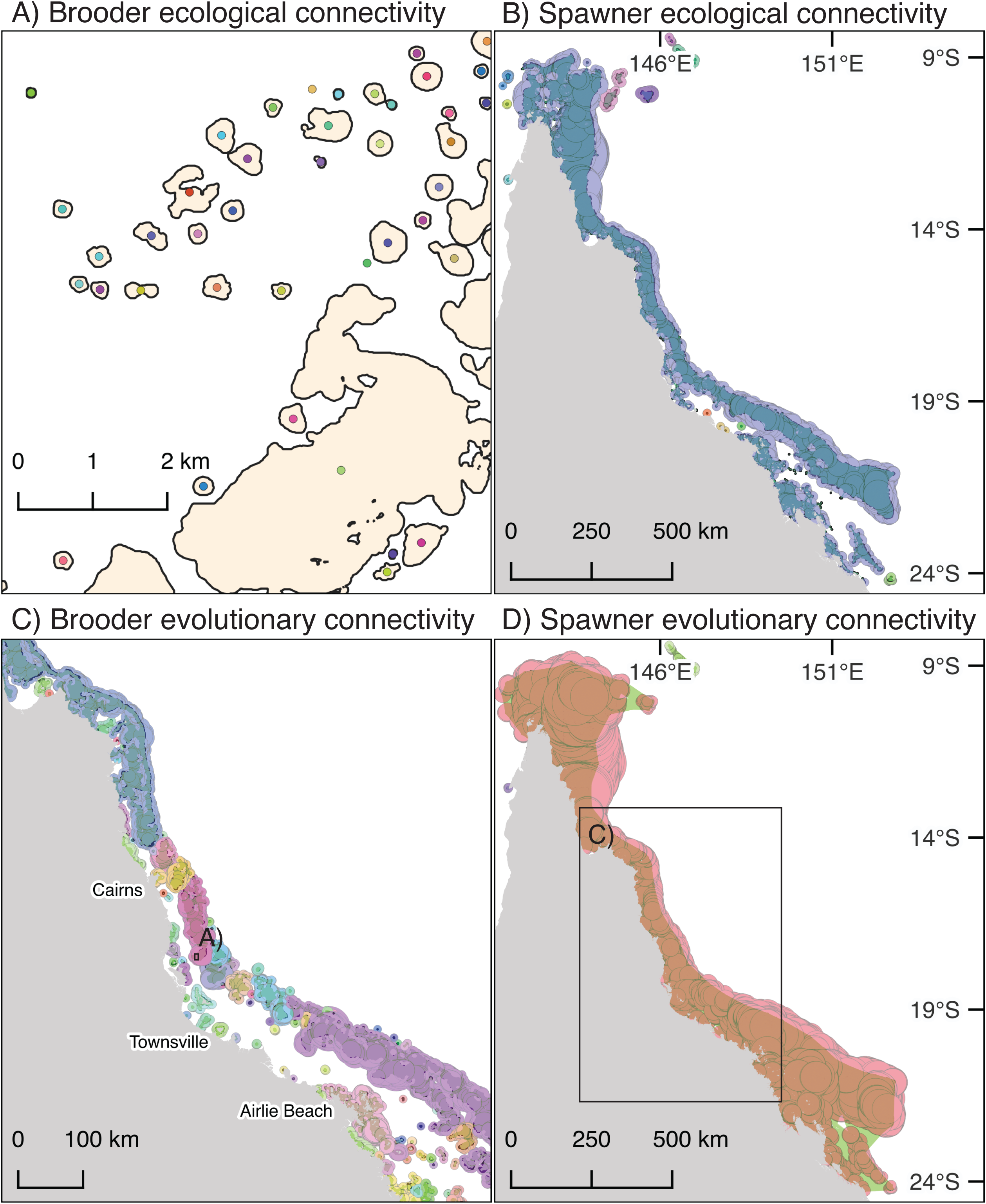
Visualising scales of connectivity among broadcast spawners and brooders across the Great Barrier Reef (GBR). A) ecological dispersal distance of 70 m (median) for Stylophora pistillata showing no connectivity across a local reef network, B) ecological dispersal distance of 27 km (median) for Pachyseris speciosa connecting the majority of the GBR into a single metapopulation network, C) evolutionary dispersal distance of 7.4 km (0.95 quantile) for Stylophora pistillata revealing multiple networks across the GBR, D) evolutionary dispersal distance of 114.5 km (0.95 quantile) for Pachyseris speciosa where the whole GBR is highly connected. Ecological connectivity is represented by median value of the Laplacian kernel and evolutionary connectivity at the 0.95 value of the distribution. Unique colours represent a distinct, unconnected components in dispersal networks. The size of nodes at centroids of reefs is proportional to the local connectivity (i.e., the number of connections it has or ‘degree’). Green lines between reef nodes represent edges.

## 4. Discussion

Dispersal distance (*σ*) and effective population sizes (*N_e_*) are two fundamental parameters that shape how populations persist, recover and adapt to environmental change (Bradburd & Ralph, 2019; Frankham, 2005; Riginos & Beger, 2022; Wright, 1931, 1946). Across global populations of diverse coral taxa, much of the variation within these two parameters was explained by reproductive mode: brooders dispersed over metre scales and had small *N_n_* (tens to hundreds), and broadcast spawners dispersed tens of kilometres and had larger *N_n_* (hundreds to thousands). A weak but positive relationship between *σ* and *N_n_* indicated that higher dispersal capacity is correlated with larger local effective population sizes. The IbD approach employed here assumes spatial homogeneity and ignores local variation: in reality ocean currents and habitat continuity will also influence larval exchange and additional ecological and demographic processes will shape *N_n_* unevenly across populations. Nonetheless, reproductive mode strongly influences both parameters providing a convenient indicator of dispersal and population size. By mapping these parameters across reef systems, we demonstrate how reproductive modes shape patterns of ecological and evolutionary connectivity (Figure 4). These estimates suggest minimum distances and sizes that would be required within a MPA network to safeguard demographic connectivity. For restoration, they provide guidelines for numbers of individuals within given areas and the distances where benefits are seen.

### 4.1 Reproductive mode predicts dispersal and population size

Reproductive mode was a strong predictor of realised dispersal distances in corals (Results; Figure 2), consistent with expectations. Broadcast spawners typically dispersed over tens of kilometres, aligning with some estimates from hydrodynamic models (Ani et al., 2024; Grimaldi et al., 2024; Thomas et al., 2014; Wood et al., 2014) and parentage and IbD-based estimates of reef fishes (Almany et al., 2013; Bode et al., 2018; Pinsky et al., 2017; Puebla et al., 2009). In contrast, brooding species exhibited highly localised dispersal, often within tens of metres, even in regions characterised by strong currents and continuous reef habitat such as the Great Barrier Reef (Almany et al., 2009). These findings contrast to earlier work reporting little difference between brooders and spawners, where low resolution markers and the confounding effects of cryptic species masked true patterns of spatial genetic variation (e.g., Ayre & Hughes, 2000; Miller & Ayre, 2008; Serrano et al., 2016).

Reproductive mode also predicted local effective population size (*N_n_*), with broadcast spawners generally showing larger *N_n_* than brooders (Results; Figure 2). High *N_n_* translates to higher adaptive capacity within local populations. The higher *N_n_* in broadcast spawners than in brooders is likely caused by the higher dispersal potential.

Despite the strong influence of reproductive mode, substantial variation was evident within modes, likely reflecting environmental and ecological context or species-specific traits. For instance, the broadcast spawner *Acropora aspera* in the Kimberley exhibited restricted dispersal (<1 km, Figure 2), likely due to extreme tidal regimes and environmental filtering limiting larval settlement and survival (Underwood et al., 2020). Furthermore, *Millepora* cf. *platyphylla* exhibited lower *N_n_* than all brooding species. These patterns highlight that while reproductive mode provides a useful first-order predictor, finer-scale variation can be significantly shaped by other traits and the environment.

Additional traits such as egg size and sexual system showed limited explanatory power, although statistical power was constrained by small sample sizes and geography. Egg size exhibited the predicted positive trend with dispersal distance in spawners but was nonsignificant (Results, Supplementary Material, ST5 and SF17) and sexual system (gonochoric vs. hermaphroditic) showed no clear pattern for either *σ* or *N_n._* These findings suggests that while such traits may influence dispersal, their effects are secondary to reproductive mode and require studies comparing species with different traits over the same geographic context. Overall, reproductive mode captures most variation in coral dispersal and local effective population size and provides a tractable basis for predicting connectivity and adaptability across coral taxa.

### 4.2 Weak but significant relationship between *σ* and *N_n_*

Local effective population size (*N_n_*) reflects the balance between genetic drift and gene flow within a population’s neighbourhood (Wright, 1943). Although dispersal influences the spatial scale over which gene flow occurs, larger dispersal distances do not always translate into proportionally larger local effective population sizes. In the case of the corals surveyed here, we observed a positive but modest relationship between *σ* and *N_n_*, with dispersal explaining only 21% of the variation (Figure 3). This indicates that while species with greater dispersal tend to experience reduced genetic drift, dispersal distance alone is not a reliable predictor of local genetic diversity.

Several processes likely contribute to this decoupling. Life-history traits affecting reproductive success, that may not necessarily covary with reproductive mode, such as variance in survival, reduce effective population size (Waples et al., 2016). Demographic processes, including disturbance regimes and sweepstakes reproduction can further amplify variance in reproductive success and reduce *N_n_* (Hedrick, 2005). Accordingly, many coral species in our study exhibited low *N_n_* (<200) despite high dispersal (Figure 2), underscoring that dispersal capacity does not guarantee genetic resilience. These findings emphasise the need to consider both dispersal and local effective population size when evaluating population vulnerability and adaptive potential.

### 4.3 Implications for conservation, restoration, and monitoring

Estimates of dispersal distance and local effective population sizes can be used directly by management for guiding MPA size and spacing requirements (Beger et al., 2022; Daigle et al., 2020; Muenzel et al., 2023). For example, an MPA network designed to ensure ecological connectivity for brooding corals should focus on maximising protected area size and preserving continuous reef habitat, rather than relying on networks of small, spaced MPAs (as spacing would need to be on the scale of metres, which rarely occurs in the real-world, Figure 4A). In contrast, a MPA network designed for broadcast-spawning corals should have a maximum distance of 20 – 100 km between reserves to protect demographic connectivity (Figure 4C). Selecting spacing based on conservative dispersal estimates for spawners therefore maximise benefits across species with a range of dispersal capacities (Grimaldi et al., 2024; Shanks et al., 2003; Wright et al., 2015).

Beyond demographic connectivity, conservation planning must consider evolutionary connectivity, the rare long-distance dispersal events that facilitate adaptive gene flow. These events may be critical for enabling range shifts and evolutionary rescue under climate change (Aitken & Whitlock, 2013; Hoffmann et al., 2021; Pidd et al., 2025). While highly dispersive species in regions with more continuous reef networks (i.e., the Great Barrier Reef) may naturally maintain such connections (Figure 4D), species with limited dispersal may require assisted gene flow to keep pace with a warming climate and sustain adaptive potential (Figure 4C). Please note that our network projections in Figure 4 rely solely on isotropic Euclidean distance buffers and represent an average of dispersal across the region rather than biophysical hydrodynamic modelling or habitat-matrix resistance models that consider location-specific heterogeneous dispersal or barriers to dispersal.

Restoration efforts should also explicitly consider local effective population size. Maintaining sufficiently large *N_n_* within restored population is essential to avoid genetic bottlenecks and preserve evolutionary resilience (Laikre et al., 2010; Waples et al., 2016). Our estimates provide practical benchmarks for the number of genetic individuals required within a given spatial extent (approximately 2*σ*) to maintain genetic diversity (*e.g.*, ∼600 equally contributing individuals across 60 km for *Pachyseris speciosa*). Importantly, even if metapopulation *N_e_* remains large, the loss of local neighbourhoods will reduce it and could destabilise population networks. Similarly, our estimates of dispersal distance will help identify the spatial scale at which we would expect to see demographic benefits from our restoration efforts.

Genetic monitoring offers a means to evaluate the success of conservation and restoration actions. Tracking *N_n_* over time can reveal changes in genetic diversity and demographic stability and integrating these trends by including our empirical estimates of *N_n_* and *σ* into spatially explicit models for a particular seascape can improve confidence in predictions of population persistence. Additionally, by incorporating our estimates into marine planning, our strategies may ultimately become more effective than existing ‘rules of thumb’. The *N_n_* values described here will also help determine critical thresholds to ensure appropriate levels of genetic diversity can be protected, contributing to goals of the Kunming-Montreal Global Biodiversity Framework (Hoban et al., 2025).

### 4.4 Recommendations and future directions

Accurate estimation of *σ* and *N_n_* depends fundamentally on spatial scale. In IbD analyses, varying the spatial length of distance ranges included in regressions and sampling window in *N_e_* estimation can substantially alter parameter estimates. Spatial scale should therefore be treated as a central component of study design and inference. Our approach explicitly evaluates scale dependence to identify robust estimates, but broader adoption of such practices is needed.

Future studies should prioritise sampling designs that span multiple distance classes and include sufficient local sampling to estimate population-level parameters (i.e., ≥30 individuals within the breeding extent 2*σ*, Neel et al., 2013). In corals, this will require continuous or interval sampling over hundreds of metres for brooders (e.g. every 10 m up to 100 and every 100 m up to 1 km) and tens to hundreds of kilometres for broadcast spawners (e.g., every km up to 10 km and every 10 km up to 100 km). Given the prevalence of cryptic species, larger sample sizes will often be necessary to ensure adequate representation of target taxa (Riginos et al., 2024).

Further work should evaluate how violations of IbD assumptions, including asymmetric dispersal, habitat discontinuity, and uneven density, bias parameter estimates under the specific ecological conditions relevant to focal taxa (e.g. SLiM, Haller & Messer, 2019). Emerging approaches for estimating *σ* (Smith & Kern, 2023) and local *N_e_* (Hancock et al., 2024) provide promising alternatives to classical workflows but they remain vulnerable to the same underlying assumption violations. Critically, progress will also require parallel estimates of physical demographic parameters, such as dispersal of non-genetic individuals and census abundance, so that genetic inferences can be calibrated against ecological reality. Accordingly, rigorous cross-method validation under realistic ecological scenarios will be essential to distinguish methodological innovation from genuine gains in biological inference.

### 4.5 Conclusion

By synthesising genetic data across coral species, we provide spatially implicit estimates of dispersal distances and effective population size grounded in population genetic theory. Reproductive mode emerges as a strong predictor of dispersal distance, while the relationship between dispersal distance and local effective population size is positive but limited. These parameters offer practical guidance for the size and spacing and scales of impact of conservation and restoration activities and provide critical inputs for eco-evolutionary models of population persistence in a rapidly changing environment.

## Acknowledgements

This paper is dedicated to Eric D. Crandall, who contributed substantially to the conceptual and analytical ideas and methods presented in this study and who passed away during its preparation. He is remembered for his creativity, kindness and generosity as a scientist and friend. This work was supported by the Reef Restoration and Adaptation Program, which funded salaries at the University of Queensland and the Australian Institute of Marine Science.

## Data accessibility

All code, filtered data, results and script documentation are available as a GitHub repository (www.github.com/kepra3/dispersal-distances) and were deposited on Zenodo (DOI: 10.5281/zenodo.20605135).

