## Supplementary Material for "Reproductive mode predicts generational dispersal distances and local effective population sizes in corals"

### Supplementary Materials

#### (i) Literature search

A literature search was performed on 6 December 2022 using the Web of Science database to find population genetic and genomic studies on corals (octocorals and hexacorals) that were appropriate for Isolation-by-Distance (IbD) analysis. The search keywords were:

(ALL=((coral*) OR (scleractinia*)) and ALL = ((dispersal) OR (rousset) OR (isolation*by*distance) OR (spatial autocorrelation) OR (ibd)) and ALL=((genetic*) OR (genomic*))) NOT ALL=(fish) NOT ALL=(sponge) NOT ALL=(ascidian) NOT ALL=(mollusc).

Search results were refined from within Web of Science database (see https://www.webofscience.com/wos/woscc/summary/bec13831-484a-461f-96bf-92cf9c17afd4-63ba3ca0/relevance/1). This yielded a total of 404 manuscripts, which were then filtered to obtain relevant studies.

Firstly, titles and abstracts were screened to retain studies focused on the target taxa- members of Octocorallia or Hexacorallia (i.e., soft or hard corals). Secondly, manuscripts were filtered to include genetic studies with ≥5 markers containing either microsatellite or Single Nucleotide Polymorphism (SNP) loci. Lastly, this search aimed to identify studies with individual-level spatial positioning of colonies, and where variant data and spatial metadata were publicly available.

Because very few studies matched these criteria, and because brooding species were more commonly represented than broadcast spawners when filtering by individual-level spatial data, we subsequently included studies with genomic population-level spatial data identified from the Web of Science search and a recent review of coral population genomic studies (Riginos et al., 2024). Population-level data refer to cases where geographic coordinates are provided for a group of individuals sampled from a localised reef area. We chose to focus exclusively genomic data for population-level datasets due to the limitations of microsatellite-based studies, which often fail to detect cryptic taxa (Riginos et al., 2024). Three additional studies (Prata et al., 2024; Meziere et al., 2025; Denis et al., 2025) were opportunistically included because data access was available to the present authors.

In total, 24 studies were included in the dispersal synthesis analyses: 14 from the Web of Science search, 6 identified from (Riginos et al., 2024) and 3 opportunistic additions, representing 32 species datasets. See ST1 for full study and dataset details.

**ST1.** *Details for all hexa-and octocoral population genetic and genomic datasets used in the meta-analysis to estimate dispersal distance ($\sigma$) and local effective population size ($N_n$). The spatial groupings refer to when each individual sample had a unique coordinate (Individual) or multiple individuals shared one coordinate (Population). Markers were either microsatellite, SNP-panel or reduced representation sequencing (RRS) or whole genome sequencing (WGS). Cryptic taxa presence indicates whether there were multiple taxa that were separated for analyses, morphological assessments are likely to vary across studies and thus taxa may not be truly morphologically cryptic please see original studies for details. Clone presence indicates statistics from clones filtered in the present study.*

| # | Study | Species | Tax group | Spatial grouping | Marker | Region | Cryptic taxa presence[1] | Clone presence[2] (Geno/Ind) | Source | $\sigma$ estimated | DOI |
|---|---|---|---|---|---|---|---|---|---|---|---|
| **1** | Moko et al. | *Heliopora coerulea* | Octo | Individual | SNP-panel | Japan | None | Yes (105/109) | Search | Yes | 10.3389/fmars.2021.702977 |
| **2** | Torres et al. | *Pocillopora acuta* | Hexa | Individual | Microsatellite | Philippines | Unknown | No | Search | Yes | 10.1007/s00227-020-03777-9 |
| **3** | Takata et al. | *Corallium japonicum* | Octo | Individual | SNP-panel | Japan | None | No | Search | Yes | 10.3389/fmars.2021.667481 |
| **4** | Underwood et al. (2020) | *Acropora aspera* | Hexa | Individual | SNP-panel | Western Australia | One available - SBA | No | Search | Yes | 10.1111/eva.13033 |
| **4 (5)** | Underwood et al. (2020) | *Isopora brueggemanni* | Hexa | Individual | SNP-panel | Western Australia | None | Yes (525/561) | Search | Yes | - |
| **5 (6)** | Costantini et al. | *Corallium rubrum* | Octo | Individual | Microsatellite | Mediterranean | None | No | Search | Yes | 10.7717/peerj.4649 |
| **6 (7)** | Lukoschek et al. | *Acropora tenuis* | Hexa | Individual | Microsatellite | Great Barrier Reef | Unknown | No | Search | Yes | 10.1111/mec.13649 |
| **7 (8)** | Gorospe et al (2016) | *Pocillopora damicornis* | Hexa | Individual | Microsatellite | Hawaii | Unknown | No | Search | Yes | 10.1371/journal.pone.0122127 |
| **7 (9)** | Gorospe et al. (2013) | *Pocillopora damicornis* | Hexa | Individual | Microsatellite | Hawaii | Unknown | Yes (45/46) | Search | No | - |
| **8 (10)** | Torda et al | *Pocillopora damicornis* | Hexa | Individual | Microsatellite | Great Barrier Reef | Two SBA. Further unknown. | No | Search | Yes | 10.1111/mec.12539 |
| **9 (11)** | Prata et al | *Agaricia agaricites* | Hexa | Individual | SNP-RRS | Curaçao | Two SBA | No | Opportune | Yes | https://dx.doi.org/10.1098/rspb.2023.1988 |
| **9 (12)** | Prata et al | *Agaricia humilis* | Hexa | Individual | SNP-RRS | Curaçao | Three SBA | No | Opportune | Yes | - |
| **10 (13)** | Sturm et al | *Montastrea cavernosa* | Hexa | Population | SNP-RRS | Caribbean | Three SH. [3] | No | Search | Yes | 10.3389/fmars.2022.835789 |
| **11 (14)** | Zhang et al | *Acropora digitifera* | Hexa | Population | SNP-WGS | Western Australia | None. | No | Search | Yes | 10.1093/molbev/msac201 |
| **12 (15)** | Galaska | *Paramuricea biscaya* | Octo | Population | SNP-RRS | Caribbean | Two SBA. | No | Search | Yes | 10.3389/fmars.2021.790929 |
| **13 (16)** | Afiq-rosli et al | *Porites lobata* | Hexa | Population | SNP-RRS | Singapore | Three SH. [3] | Yes 1: 41/43 | Search | Yes | 10.1111/eva.13276 |

| | | | | | | | | | | | |
|---|---|---|---|---|---|---|---|---|---|---|---|
| | | | | | | | | 2: 34/37<br>3: 47/49 | | | |
| **13 (17)** | Afiq-rosli et al | *Pocillopora acuta* | Hexa | Population | SNP-RRS | Singapore | Four SH. [3] | Yes<br>3: 27/42 | Search | Yes | - |
| **14 (18)** | Matz et al | *Acropora millepora* | Hexa | Population | SNP-RRS | Great Barrier Reef | None. | No | Search | Yes | 10.1371/journal.pgen.1007220 |
| **15 (19)** | Leydet et al | *Oculina patagonica* | Hexa | Population | SNP-WGS | Mediterranean | None | No | Search | Yes | 10.1111/mec.14702 |
| **16 (20)** | Bongaerts et al | *Agaricia fragilis* | Hexa | Population | SNP-RRS | Caribbean | Two SBA. | No | Riginos et al (2024) | Yes | 10.1126/sciadv.1602373 |
| **16 (21)** | Bongaerts et al | *Stepahanocoenia intersepta* | Hexa | Population | SNP-RRS | Caribbean | None. | No | Riginos et al (2024) | Yes | 10.1126/sciadv.1602373 |
| **17 (22)** | Bongaerts et al | *Pachyseris speciosa* | Hexa | Population | SNP-WGS | Great Barrier Reef | Three SBA. | No | Riginos et al (2024) | Yes | 10.1016/j.cub.2021.03.028 |
| **18 (23)** | Riveria | *Porites lobata* | Hexa | Population | SNP-RRS | Palau | Four SBA. | No | Riginos et al (2024) | Yes | 10.1038/s42003-022-04315-7 |
| **19 (24)** | Shilling | *Porites asteroides* | Hexa | Population | SNP-RRS | Caribbean | Three SBA. | No | Riginos et al (2024) | No | 10.1007/s00338-023-02417-0 |
| **20 (25)** | Sturm | *Montastrae cavernosa* | Hexa | Population | SNP-WGS | Cuba | Three SH. [3] | No | Riginos et al (2024) | No | 10.1038/s41598-020-72112-5 |
| **21 (26)** | van Oppen | *Pocillopora damicornis* | Hexa | Population | SNP-RRS | Great Barrier Reef | None. | No | Riginos et al (2024) | Yes | 10.1111/mec.14763 |
| **22 (27)** | Voolstra | *Pocillopora meandrina* | Hexa | Population | SNP-RRS | Pacific | Five SH.[3] | Yes<br>2: 34/39 | Riginos et al (2024) | Yes | 10.1038/s44185-023-00020-8 |
| **22 (28)** | Voolstra | *Porites lobata* | Hexa | Population | SNP-RRS | Pacific | Four SH. [3] | No | Riginos et al (2024) | Yes | - |
| **22 (29)** | Voolstra | *Millepora cf. platyphylla* | Octo | Population | SNP-RRS | Pacific | Two SH. [3] | No | Riginos et al (2024) | Yes | - |
| **23 (30)** | Meziere | *Stylophora pistillata* | Hexa | Population | SNP-RRS | Great Barrier Reef | One available - SBA. | No | Opportune | Yes | 10.1126/sciadv.adt2066 |
| **23 (31)** | Meziere | *Pocillopora verrucosa* | Hexa | Population | SNP-RRS | Great Barrier Reef | One available - SBA. | No | Opportune | Yes | - |
| **24 (32)** | Denis | *Acropora spathulata* | Hexa | Mix | SNP-WGS | Great Barrier Reef | None. | No | Opportune | Yes | 10.1101/2025.10.14.682263.abstract |

[1]: SBA = separated by authors, SH = separated here

[2]: Authors likely have removed clones prior.

[3]: Authors have indicated that there are cryptic taxa present but did not provide metadata to identify which samples were which taxon.

#### (ii) Variant file filtering

To ensure consistency amongst the data used in the synthesis, standardised filtering was applied to all genomic datasets. Filtering was not conducted on the individual-level microsatellite studies, as these datasets had already been pre-filtered by their respective authors.

For genomic datasets, standard filters were applied as follows: only bi-allelic SNPs retained; SNPs covered by < 50% of individuals were removed; indels (when present) were excluded; a minimum depth of 5 reads and a maximum depth of three times the mean site depth were imposed; individuals with > 50% missing data across SNPs were removed; and the minor allele count was set to a minimum of three.

As final filtering steps, thresholds for SNP missingness and subsampling to reduce physical linkage were set. These parameters varied across datasets, with SNP coverage thresholds ranging from 70-100% of individuals and minimum distances between retained SNPs 20-50 kb for datasets with genomic references, or one SNP per 200-300 bp for datasets without a reference (i.e., one SNP per read locus).

Removing physically linked SNPs is essential because both the Isolation-by-Distance regression and linkage disequilibrium-based effective population size ($N_e$) estimates assume independence among loci. Retaining only a few thousand SNPs provides sufficient power to detect Isolation-by-Distance patterns and to estimate $N_e$ reliably using linkage disequilibrium methods (see Waples, 2025). Full filtering details for each dataset are available on the associated GitHub repository (www.github.com/kepra3/dispersal_distances).

For demonstration purposes, we use one example dataset, *Pocillopora meandrina* from (Voolstra et al., 2023) to show each step of the pipeline below where specified.

#### 1. Consistent formats

All datasets were standardised into a consistent data frame format, with individuals as rows and genotypes as columns. Additional columns were included for population identity, cryptic taxon identity (when provided by authors), and spatial coordinates.

Spatial data were converted into Euclidean-distance coordinate space to ensure consistency across datasets and for ease of manipulation. When coordinates were provided in a geographic coordinate system (WGS84), great-circle distances were first calculated using the Haversine formula, and these were then projected into Euclidean coordinates via Principal Coordinate Analysis (PCoA) for downstream isolation-by-distance and population grouping analysis. When only pairwise spatial distances were provided by authors, PCoA alone was applied to derive Euclidean coordinates.

#### 2. Clone and cryptic taxa detection and setting distances, dimensions and groups

##### 2.1 Genetic distance distributions

To investigate the presence of clones and cryptic species, distributions of genetic relatedness (Loiselle’s kinship coefficient, estimated using SPaGedi v1.3 Hardy & Vekemans, 2002) were examined for multiple peaks (indicating cryptic taxa) and high-relatedness outliers (indicating clones). Genetic relatedness was regressed with spatial distance to assess the spatial distribution of these putative clones and cryptic groups (e.g., spatially proximate clones or sympatric cryptic species) and to evaluate their potential influence on the isolation-by-distance relationship.

When multiple peaks were found in the relatedness distributions and created unexpected structuring patterns across space (e.g., higher relatedness than expected at far distances) or when authors of the original studies noted the presence of cryptic taxa, analyses to detect cryptic groups were subsequently applied (see Section 2.2).

In SF1A, the distribution of Loiselle’s kinship shows multiple peaks which may be due to spatial genetic differentiation, however, when plotted over distance, low relatedness and high relatedness pairs are seen to be both spatially proximate and distant suggesting that reproductively isolated groups are found in sympatry. Indeed, Voolstra et al (2023), described five distinct genetic groups within *Pocillopora meandrina*, thus we separated individuals among these groups (Section 2.2) and repeated the pairwise relatedness distribution and spatial correlation analysis for each group. Please note that we were unable to match which cluster was which from the original study as authors did not specify which samples mapped to the clusters.

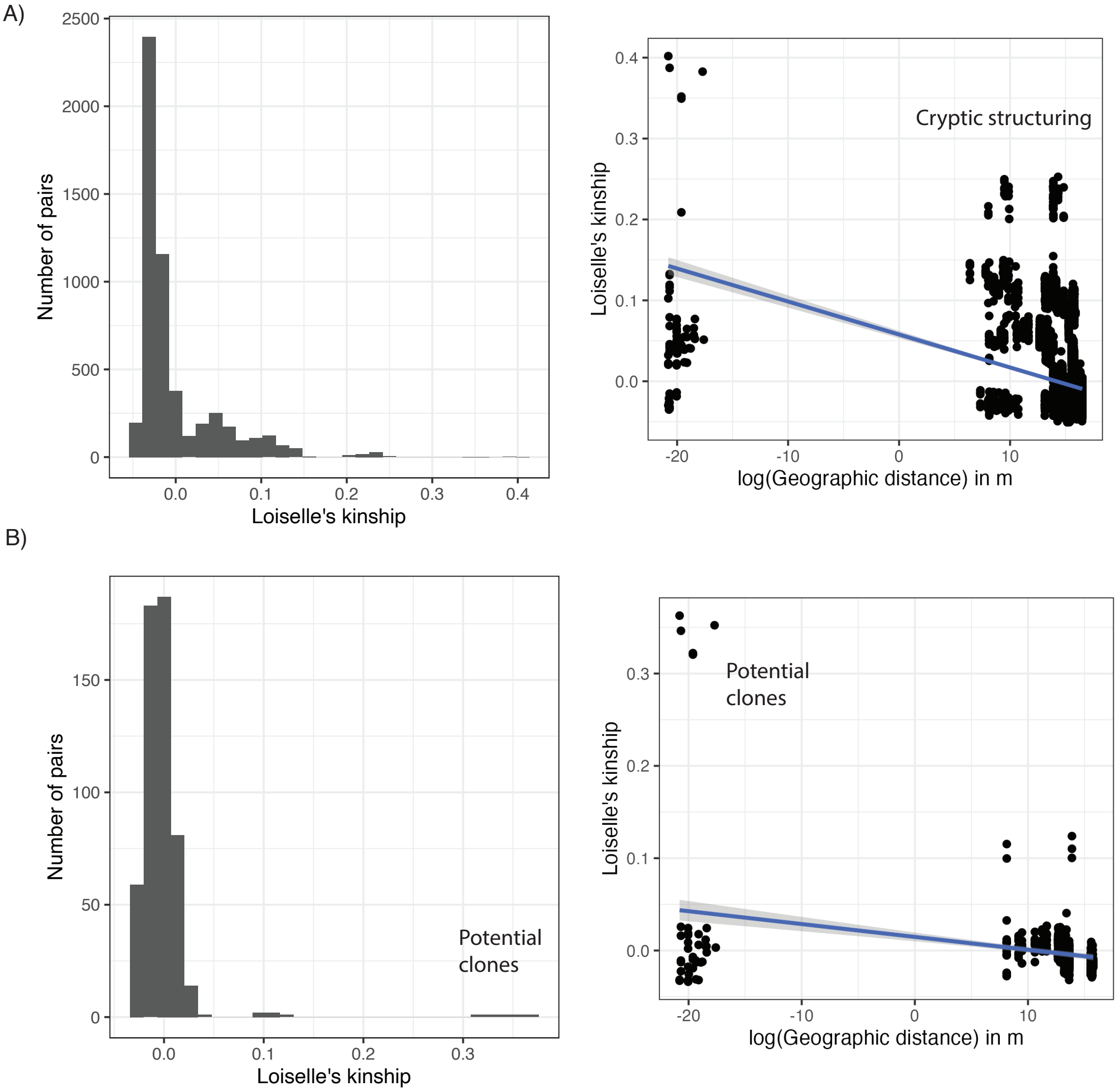


**SF1.** *Genetic relatedness patterns for Pocillopora meandrina dataset from Voolstra et al (2023). (left) a distribution of Loiselle’s kinship and (right) Loiselle’s kinship regressed across the logarithm of geographic distance. A) is the dataset before separation of cryptic taxa showing the unexpected distribution of relatedness over space and B) shows and additional high relatedness cluster of potential clones.*

Putative clones (individuals exhibiting high relatedness and spatial proximity) were reduced to a single representative by randomly retaining one representative. In SF1B, after cryptic taxa separation, four pairwise combinations show high relatedness in spatial proximity and thus for the analysis dataset these were reduced to one representative per genotype.

Across all studies, the proportion of clonal individuals per dataset was low (mean genotypic richness was 93.5% for datasets with clone presence, see ST1) suggesting that clonal reproduction and the dispersal of clones likely have limited effects on overall patterns of spatial genetic variation. Many studies had already removed clones from the analysis datasets available (e.g., Bongaerts et al., 2017; Meziere et al., 2025; Prata et al., 2024). Nonetheless, because most studies were not designed specifically to assess clonality, the true extent and spatial distribution of clonal individuals remain uncertain for many coral species. Including clones in dispersal analysis without explicit sampling designs for describing clonal distributions would bias interpretations of clonality’s role in shaping the spatial distributions of genetic variation.

#### 2.2 Separate cryptic taxa

To identify and separate cryptic taxa, a Principal Component Analysis (PCA) was performed using the R package ‘adegenet’ via the function *dudi.pca()*. Missing data were imputed using the mean genotype, ensuring that individuals with missing sites were positioned near the centre of the PCA space. The PCA was conducted with all PCs (n = loci - 1).

When distinct clusters were observed across the first two principal component axes and the individuals within different clusters were geographically sympatric, these were considered evidence of cryptic taxa (following (Riginos et al., 2024)). The number of cryptic groups were determined from visually observing the PCA plot or from the number of taxa described by the original authors. We initially used PCA instead of Discriminant Analysis of Principal Components (DAPC) to avoid forcing clusters on the data if they were not obviously present.

Group assignments were determined using the function *find.clusters(),* which applies k-means clustering. Parameters were set to use the variation explained by the first two PCs *(n.pca = 2)* and the predetermined number of clusters *(max.n.clust = clusters and n.clust = clusters)*. These results were then used in a Discriminant Analysis of Principal Components (DAPC), implemented via *dapc()*, using the same two PCs *(n.pca = 2)* and the number of discriminant axes equal to the number of clusters - 1 *(n.da = clusters-1).* This analysis generated posterior probabilities of assignment to each group. Individuals with probabilities $P > 0.9999$ for a certain group were retained and thus admixed individuals were removed. If outlier individuals remained that were not explained by geography, they were manually removed based on PCA assignment. Such individuals may represent (1) recent-generation hybrids, (2) data-deficient samples, or (3) undersampled taxa. In SF2A the clusters are assigned and non-fully assigned individuals removed, however, two outliers remain. In SF2B, these outliers were manually removed.

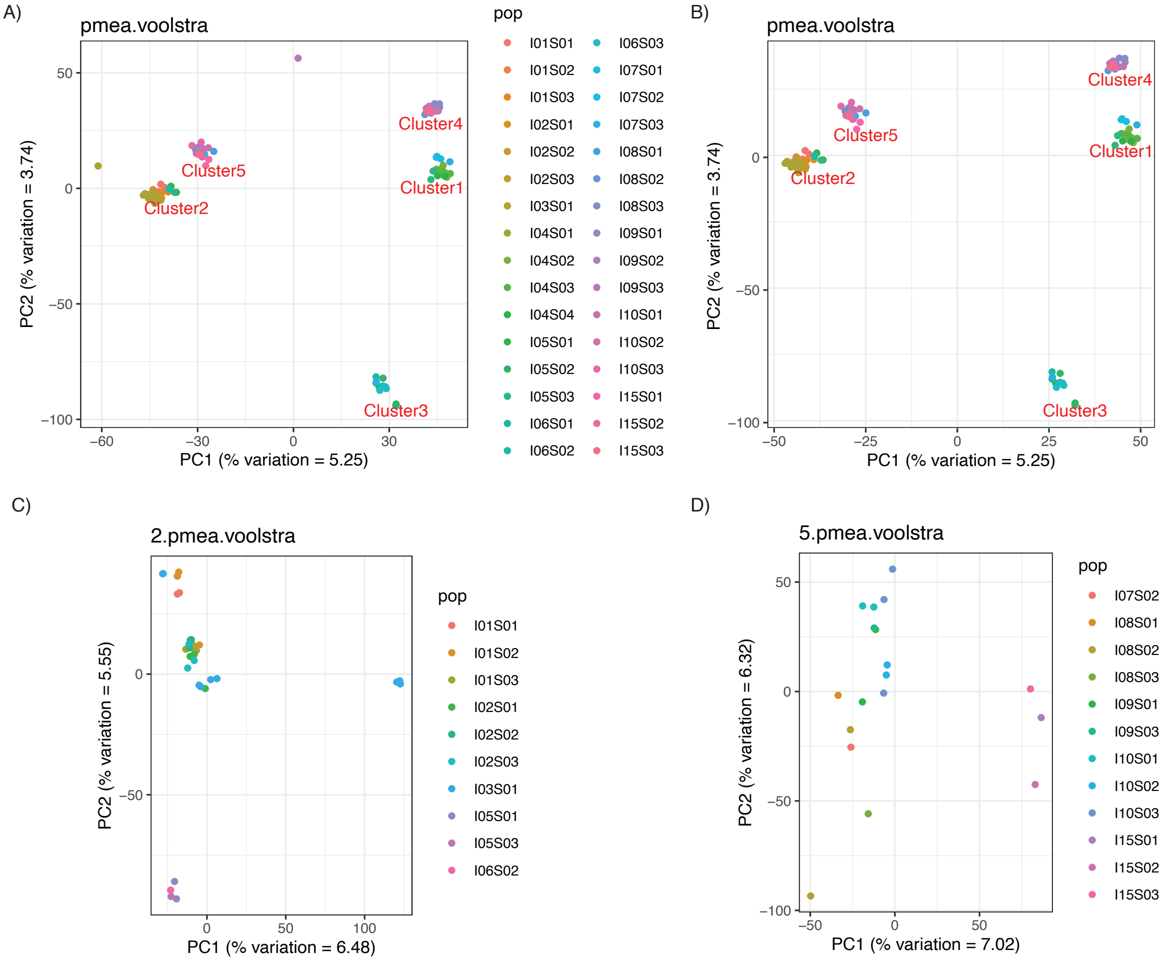


**SF2.** *Principal components analysis (PCA) and cluster assignment of genomic samples of Pocillopora meandrina. from Voolstra et al (2023) where five clusters were determined from the original manuscript. In all PCA plots each point represents an individual and their coordinate represents a multi-dimensional summary of their genetic variation and the individuals are coloured by the sampling location. Panel A is the PCA conducted on the data where five main clusters are seen with two outlier individuals. The cluster assignment is from the DAPC results with n.clust=5 and any samples with admixed proportions were removed. Panel B shows the PCA where outlier individuals were manually removed. Panel C shows the PCA of cluster 2 now named ‘2.pmea.voolstra’ where the clustering now follows geographic partitioning. Panel D shows the PCA of cluster 5, ‘5.pmea.voolstra’, the closest cluster to 2, also now follows geographic partitioning.*

After separating groups, additional PCAs were performed within each cluster to confirm that no further unexplainable genetic structure persisted. In SF2C, the cluster 2 group now named ‘2-pmea.voolstra’, which is our representative dataset across the steps, shows geographic separation of individuals and its most closely-related cluster 5-pmea.voolstra where in SF2D shows the same pattern.

#### 2.3 Spatial distance intervals and habitat dimensions

##### 2.3.1 Spatial distance intervals

A range of spatial scales for the IbD regressions and for effective population size estimation was used to identify the most reasonable spatial scale reflecting recent drift and migration (i.e., distances from minimum distance $\sigma$ to maximum distance $10\sigma$ - $50\sigma$ once $\sigma$ is estimated; see Figure 1) and the population neighbourhood extent not affected by IbD (i.e., the extent equating to the neighbourhood size $4\pi\sigma^2$; see Figure 1).

To select a range of distances, appropriate for each dataset for both IbD analysis and effective population size estimation, distributions of pairwise spatial distances were plotted at various spatial scales ($10^{-2}$, $10^{-1}$, $10^0$, $10^1$ ... $10^n$ metres) up to the maximum distance between samples. Distances were chosen by dividing the dataset into even partitions for each order of magnitude, followed by manual filtering to remove values that were too small for certain taxa (e.g., across centimetres) or highly similar. In SF3, five magnitudes of distances are present in the dataset, and the dotted lines represent suggested distance intervals by using five quantiles (0.2, 0.4, 0.6, 0.8, 1) within each magnitude labelled as ‘Quantiles’. These are filtered to be ‘Initial DISTS’ which are the intervals that were the spatial scales used in the IbD (Section 3) and effective population sizes analyses (Sections 2.4 and 4). Specifically, we filtered out the intervals across 0.001 m because these distances are nonsensical for this species and likely exist from error in conversion from WGS84 to Euclidean coordinates as this dataset did not have individual-level sampling. We also removed intervals that did not substantially increase the cumulative pair number or if distances intervals of that magnitude were highly similar and there were already many distance scales represented (see ST4 for specific chosen distance intervals for each of the datasets). The ‘Final DISTS’ represent the intervals were chosen as either they provided estimates (i.e., significant IbD slopes and non-null or infinite effective population size estimates) or they passed checks for reliability (see Sections 2.4, 3 and 4).

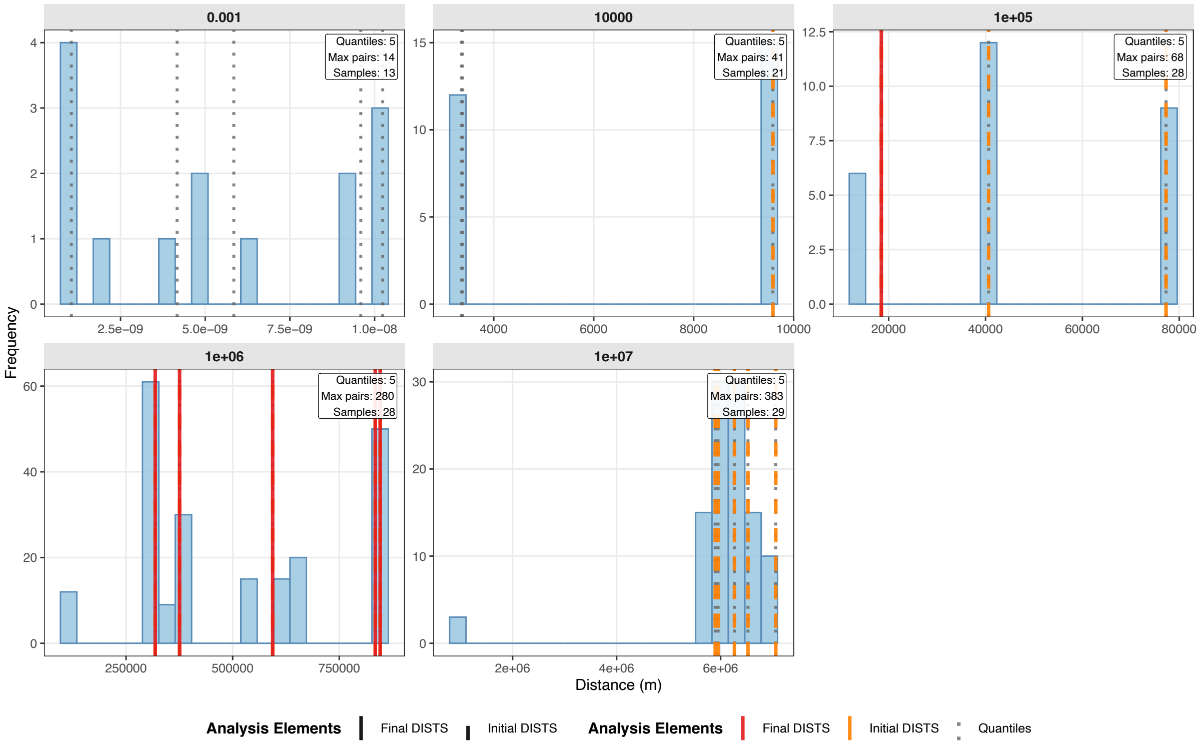


**SF3.** *Spatial distance partitions for 2-pmea.voolstra-no-clones, a cryptic cluster of Pocillopora meandrina from Voolstra et al., (2023), using pairwise spatial distances among genetically sampled individuals. The spatial partitioning of the dataset was to conduct Isolation-by-Distance regressions and effective population size estimates at multiple spatial scales, we call these partitions ‘distance intervals’. The separate graph panels correspond to each magnitude of spatial distance present in the data (0.001, 10000, 1e+05, 1e+06 and 1e+07) and each graph is the frequency of the pairwise distances at that magnitude. The dotted gray lines represent quantile lines partitioning the distances at each magnitude into roughly equal five partitions. The orange Initial*

*DISTS represent the intervals that were input into analysis after filtering of the quantile lines and the red line represent the final DISTS that were used to estimate $\sigma$ and effective density. The text panels within each graph show statistics for the number of pairs shown, the cumulative number including pairs from the previous magnitude and the samples represented. For some of the quantiles they were of similar distances or did not increase the number of pairs significantly (i.e., one distance each in 1e+05, 1e+06 magnitude and 1+07 magnitude) and for others the scales were too small and removed (i.e., all intervals at magnitude 0.001 and one at 10000 magnitude).*

##### 2.3.2 Habitat dimensions

Depending on habitat dimensionality, either geographic distance (for one-dimensional habitat) or the logarithm of geographic distance (for two-dimensional habitat) were used when regressing genetic relatedness against geographic distance (see Section 3 for further details).

To determine the dimensionality of the habitats for each distance interval (from Section 2.3.1), the dataset was separated in multiple spatial groups (see Section 2.4). For each spatial group in the distance interval, the ratio of the width of the sampling area to its total area was calculated. A linear regression line was first fit through the geographic data and rotated so that it was parallel to the x-axis, aligning the longest edge of the sampling area to this axis. The width-to-area ratio was then calculated as,

$$Width\ to\ area\ ratio = \frac{y_{max}-y_{min}}{(y_{max}-y_{min})\cdot(x_{max}-x_{min})} \qquad \text{eq. 1}$$

Habitat with a ratio $\leq 0.1$ (width $\leq 10\%$ of the total area) were classified as one-dimensional, while habitats with a ratio $>0.1$ were classified as two-dimensional. This follows Rousset (1997, Fig. 4), where ratios above 0.1 indicate that the IbD relationship shifts from linear to exponential. In cases where there were multiple groups at a distance interval (see Section 2.4) and habitats were of varying dimensionality, 2D was used as overall dimensionality.

In SF4, the panel A shows three sampling points at ‘Site 1’ that were grouped at distance interval 318400 m (at distance interval 318400 m multiple sites exist corresponding to each group, see Section 2.4), a linear regression line was fit through these 1) and the points were rotated so that the regression line would be parallel to the x-axis 2). Then the width-to-area ratio is taken which equated to 0.007 which is less than 0.1 and thus this habitat was assigned as one-dimensional (1D). In panel B, at distance interval 846100 m at Site 1 six sampling points are regressed 1) and rotated 2) and the width-to-area ratio is $>0.01$ at 0.36.

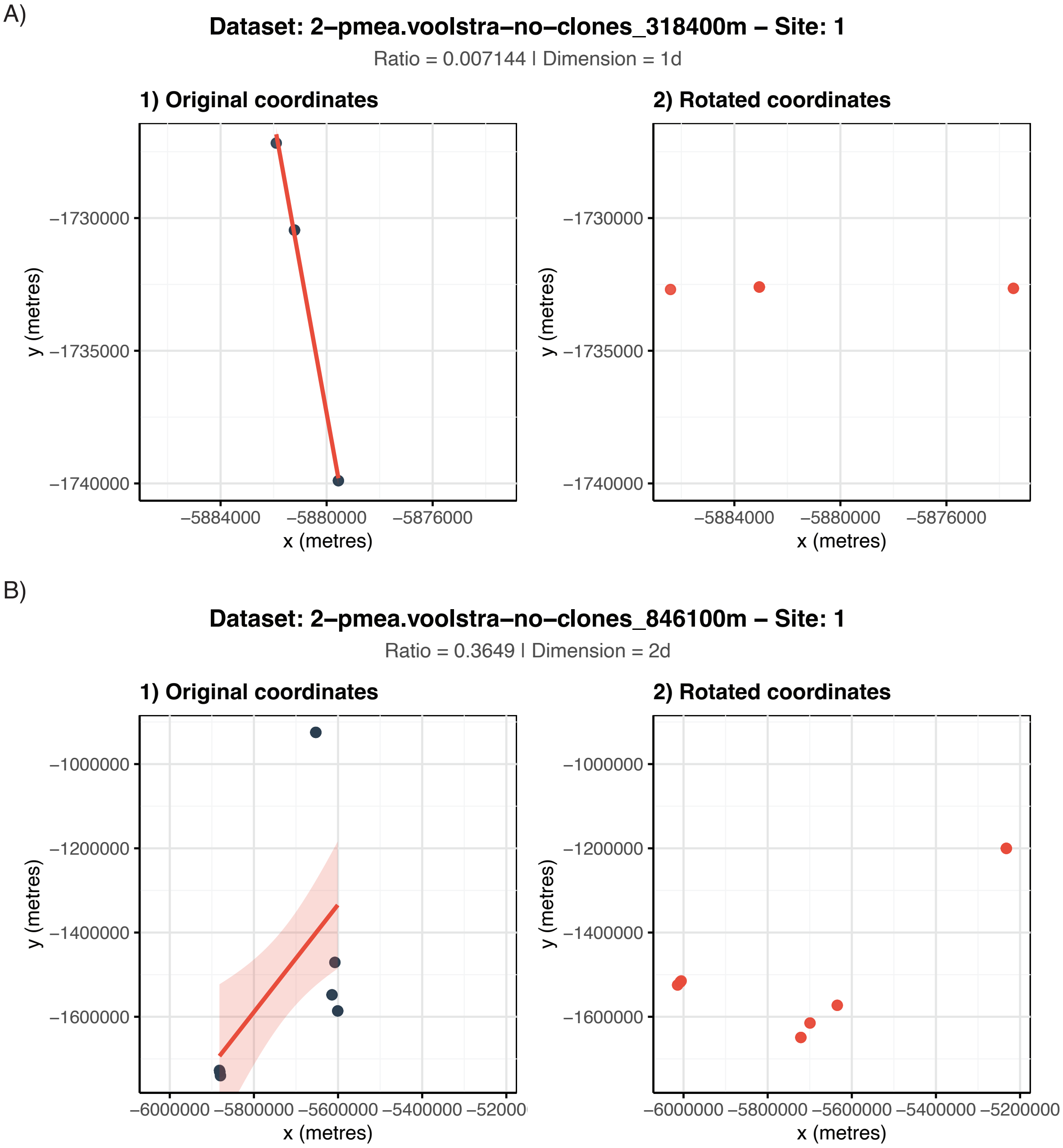


**SF4.** *Habitat dimensions at different sites at different distance intervals. Panel A presents the first site (Site 1) at distance interval 318400m, here they are three sampling locations in roughly a straight line. A straight line is fit and then the coordinates are rotated so that the longest axis is along the x-axis then the width to area ratio is assessed to determine dimensionality here the ratio is much less than 0.1 and thus the habitat is one-dimensional. Panel B represent the first site (Site 1) at the distance interval 846100m, the sampling points are arrayed in two dimensions as determined by the width to area ratio being >0.1. These are two of the distance intervals were determined in SF3.*

#### 2.4 Grouping individuals

To estimate local effective population size ($N_n$) and density ($D_e$) across multiple spatial scales and to find the most appropriate spatial scale, we apply hierarchical grouping across multiple distance intervals previously ascertained in Section 2.3.1. Neel et al. (2013) assessed biases by grouping simulated individuals at multiple different spatial scales and comparing estimates of inbreeding $N_e$ using the linkage disequilibrium method and known $N_e$. They found that:

1. Estimating $N_e$ at the size of the breeding extent ($4\pi\sigma^2$) or smaller yields accurate estimates where $N_e$ equates $N_n$, and
2. Assessing $F_{IS}$ with increasing spatial groupings (windows) can identify the window size at which the Wahlund effect occurs (i.e., artificially inflated $F_{IS}$). Using groups smaller than this window provides accurate estimates.

We adopt these two concepts to select appropriate population groups for estimating $N_n$ and $D_e$ and explain this as an expanding windows approach. While estimating an accurate $N_n$ is one of our aims, estimating accurate $D_e$ is another. Estimating $N_n$ at windows smaller than the breeding extent can give accurate estimates (Neel et al., 2013), however as the areas are different the densities will be dramatically different. Thus, in our pipeline we aim for the extent (denominator for $D_e$ calculation) to be within the confidence intervals of $4\pi\sigma^2$ (for 2D habitat) (as illustrated in Figure 1).

Using hierarchical clustering, each dataset was split into groups at each spatial distance interval previously determined, where groups comprise of individuals separated by distances less than the specified interval. To not confuse the distance intervals used for regression, we call these new dataset divisions, ‘windows’. The *hclust()* function in the R package ‘stats’ v4.3.1 was applied to the spatial distance matrix using the *complete* method. The resulting tree was converted into named groups using *cutree()*. For each spatial window, habitat dimensionality for each group was assessed (see 2.3.2). When the same groupings occur at different spatial windows, the group from the higher window is removed. Only groups with $\geq 10$ individuals were used in the $N_n$ calculations.

In SF5, for five spatial windows (18480 m, 318400 m, 593800 m, 846100 m and 7060222 m) unique groupings with at least 10 individuals are present, these groups are shaded. Other windows from the distance intervals determined in SF3 are not included because they either created the same clustering patterns as five windows in SF5 or there was unique clustering but none of the unique clusters had at least 10 individuals.

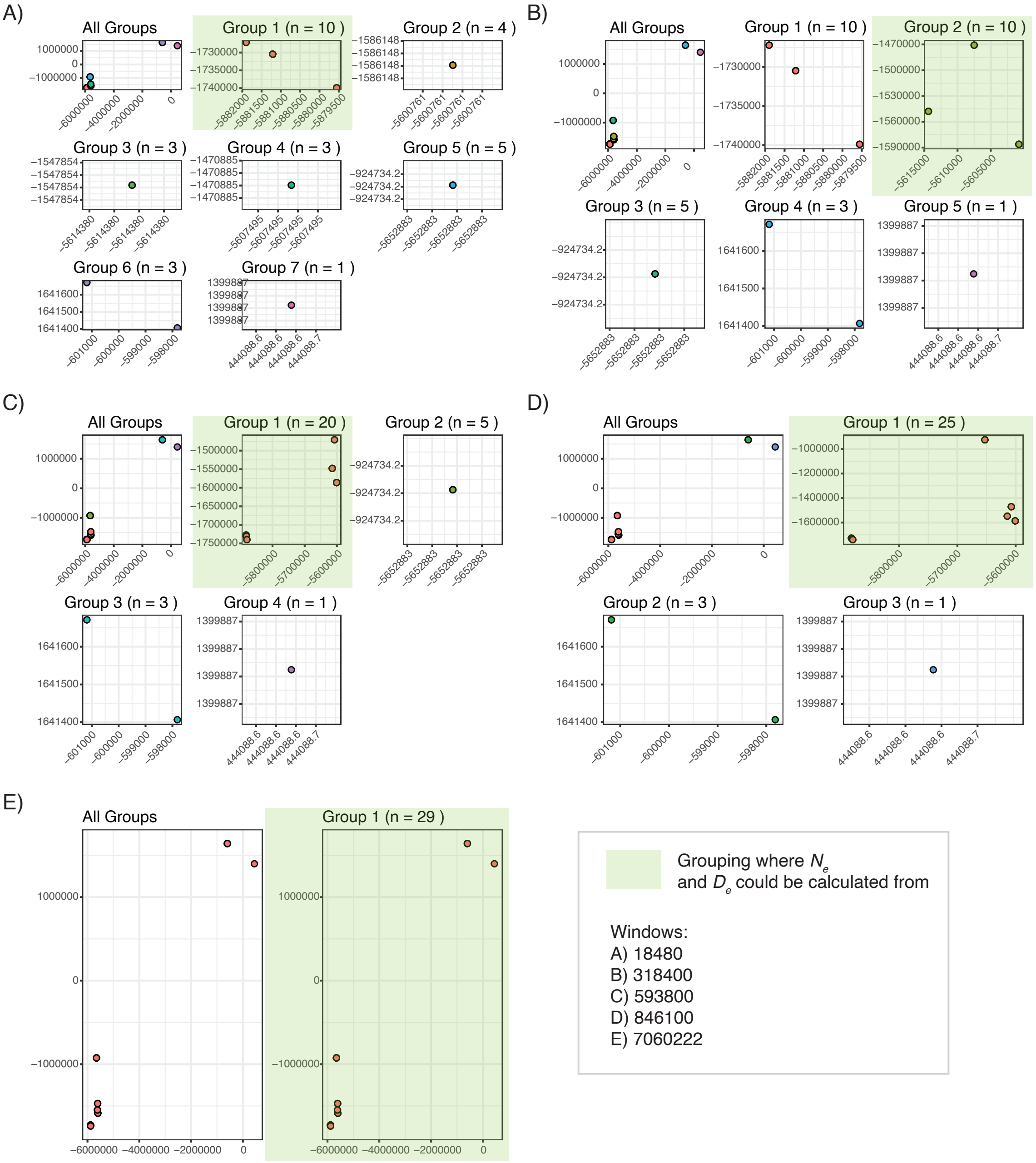


**Figure S5.** *Groupings of individuals for Pocillopora meandrina cryptic cluster 2-pmea.voolstra-no-clones from Voolstra et al., (2023) using spatial distance windows for hierarchical clustering where individuals are grouped at distances equal to or less than the distance window. Points represent individual samples and x and y axes are Euclidean coordinates in metres transformed from geographic cartesian coordinates. Each panel A, B, C, D, E shows how the groupings are spatially partitioned for each window. Only groups where there are at least 10 individuals were used to calculate effective population size (Ne) and effective density (De), and these groups are shaded. Occasionally the same group is represented at multiple windows (A and B), this is corrected for in the density calculations as replicates are removed.*

$F_{IS}$ is plotted for each window and assessed for increasing values with increasing distance. $F_{IS}$ will be affected both by inbreeding within populations and Wahlund effects (admixture) due to grouping multiple populations, where we want to identify the appropriate window size threshold that is free from the Wahlund effect as $N_e$ will be downwardly biased by Wahlund effects (Neel et al., 2013). $F_{IT}$ should behave similarly to $F_{IS}$, when artificially inflated and

$F_{ST}$ showed be reduced (as opposed to increasing with within population inbreeding), so we plot these as well.

In SF6, $F_{IS}$ is shown at the five windows. The increase in $F_{IS}$ likely due to the Wahlund effect is evident for the third, fourth and fifth windows. The FIS values are all negative likely to due to high heterozygosity within this taxon. Only a single group per window was present (except for at ~300,000 m) limiting comparison of $F_{ST}$ and $F_{IT}$ metrics to one instance. All groupings were kept to evaluate $N_n$ at each window in combination with the $F_{IS}$ window analysis.

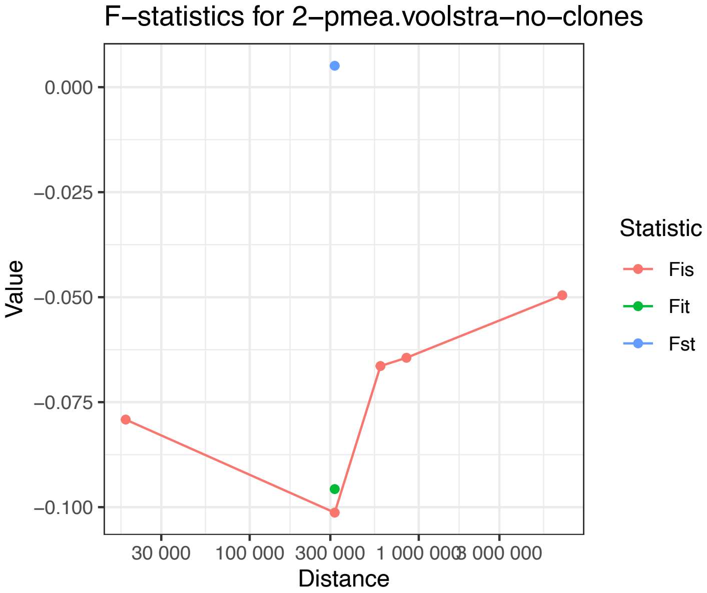

,

**SF6.** *F-statistics for population groups at each window. Genetic samples of Pocillopora meandrina cryptic cluster 2-pmea.voolstra-no-clones from Voolstra et al., (2023).*

#### 3. Estimating Sp

Isolation-by-Distance (IbD) regressions were performed in SPAGeDi v1.3 (Hardy & Vekemans, 2002) using $r$ (Loiselle’s coefficient of kinship). Loiselle’s kinship is a relative measure of relatedness that is robust to deviations from Hardy-Weinberg equilibrium, including both inbreeding and outbreeding. Because it standardises relatedness relative to the sample mean, it is not biased by an excess or deficit of heterozygosity, making it particularly suitable for datasets with variable levels of inbreeding or outcrossing, as often observed in corals. This property ensures that IbD patterns are detected consistently across populations with differing levels of heterozygosity.

Regressions were performed across the distance intervals previously defined in Section 2.3.1, using either standard geographic distance or the logarithm of geographic distance depending on the determined habitat dimensionality for each interval (Section 2.3.2). The minimum distance was set to 10% the maximum distance to meet the regression scale requirement illustrated in Figure 1 (e.g., if the maximum distance is $10\sigma$, then the minimum distance will be $\sigma$). Only slopes that were statistically significant (jack-knifed confidence intervals not spanning zero) were retained. The slope of each regression was used to calculate the *Sp* statistic following Vekemans & Hardy (2004),

$$Sp = \frac{\beta}{1-r_1} \qquad \text{eq. 2}$$

Where $\beta$ is the slope of the regression of relatedness against the geographic distance, and $r_1$, is the mean kinship coefficient between individuals within the first distance interval (*i.e.*, nearest neighbours). The inverse of *Sp*, provides an estimate of the genetic neighbourhood size, representing the spatial scale at which 80% of mating events take place and we are unlikely to observe much genetic differentiation across space (Wright, 1946) and this value is input in the equation in Figure 1 to estimate $\sigma$ when paired with effective density ($D_e$).

To evaluate the reliability and biological consistency of the IbD signal, the spatial autocorrelation pattern of *r* was examined. Where, the mean *r* value was calculated at each distance interval. In theory, *r* is expected to be positive at short distances, decrease with distance and reach zero (reaching negative values is not necessary and as $r = 0$ is unrelated). Positive *r* values indicate that individuals are more related than expected by chances, whereas negative values indicate they are less related than expected. (Smouse & Peakall, 1999), proposed that the distance at which *r* reaches zero represents the spatial extent of the genetic neighbourhood. However, this distance is highly sensitive to sampling design. For example, using the same data with limited sampling, *r* reaches zero at 1 m, whereas with extended sampling the intercept was beyond 100 m (Fig 1 in Vekemans & Hardy, 2004). Although the y-intercept distance may vary, the slope between positive and zero *r* typically remains stable across the sampling schemes. Therefore, slopes estimated from distance intervals bracketing the distance where $r = 0$ should capture the true decay of related to unrelated individuals. Thus, slopes from before or beyond are excluded. Furthermore, spurious correlations which may appear at one distance interval and disappear at the next without r crossing zero, were considered artefacts potentially due to low or uneven sampling and therefore excluded. While this conservative filtering approach may occasionally remove true signals, it ensured that only robust and biologically interpretable distance intervals were retained.

In SF7, after the first interval the proceeding intervals return $r = 0$, then after 7 intervals $r > 0$ thus the five larger distance intervals are removed.

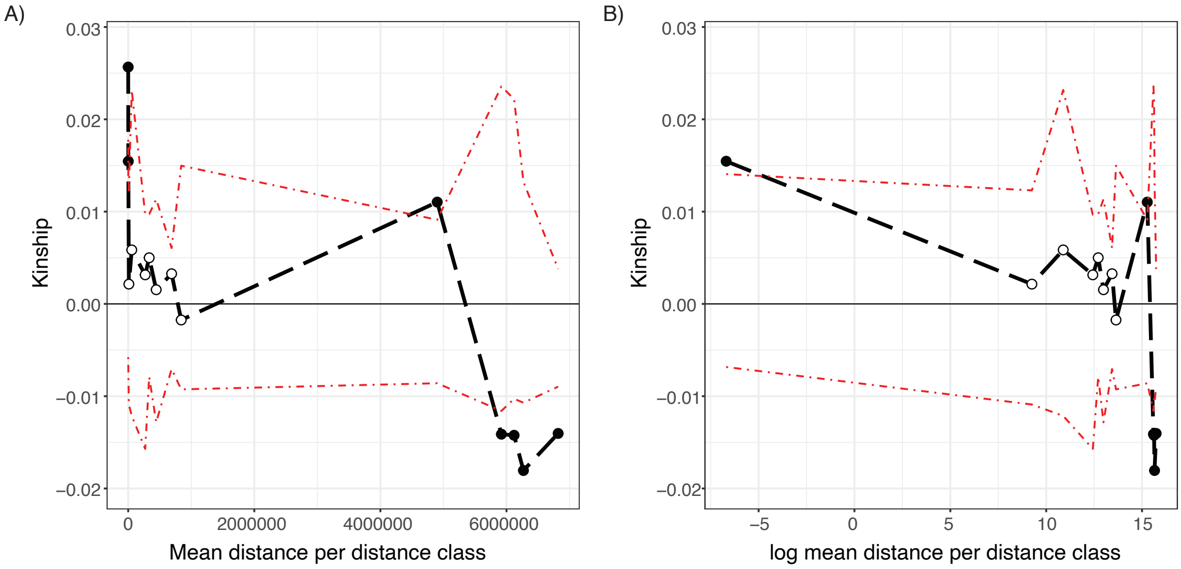


**SF7.** *Mean kinship (r, Loiselle’s kinship) at each distance interval across all distance intervals using geographic distance in A) and log of geographic distance in B). In the first distance interval r is positive (and at 0 distance in panel A), then r becomes 0 for seven distance intervals and then r > 0 for the remaining 5 intervals. The first and last five distance intervals are excluded from analysis.*

Each regression with different distance intervals includes recalculation of $r$ across the specified minimum and maximum regression distances. In SF8, these produced regressions and *Sp* estimates for six distance intervals.

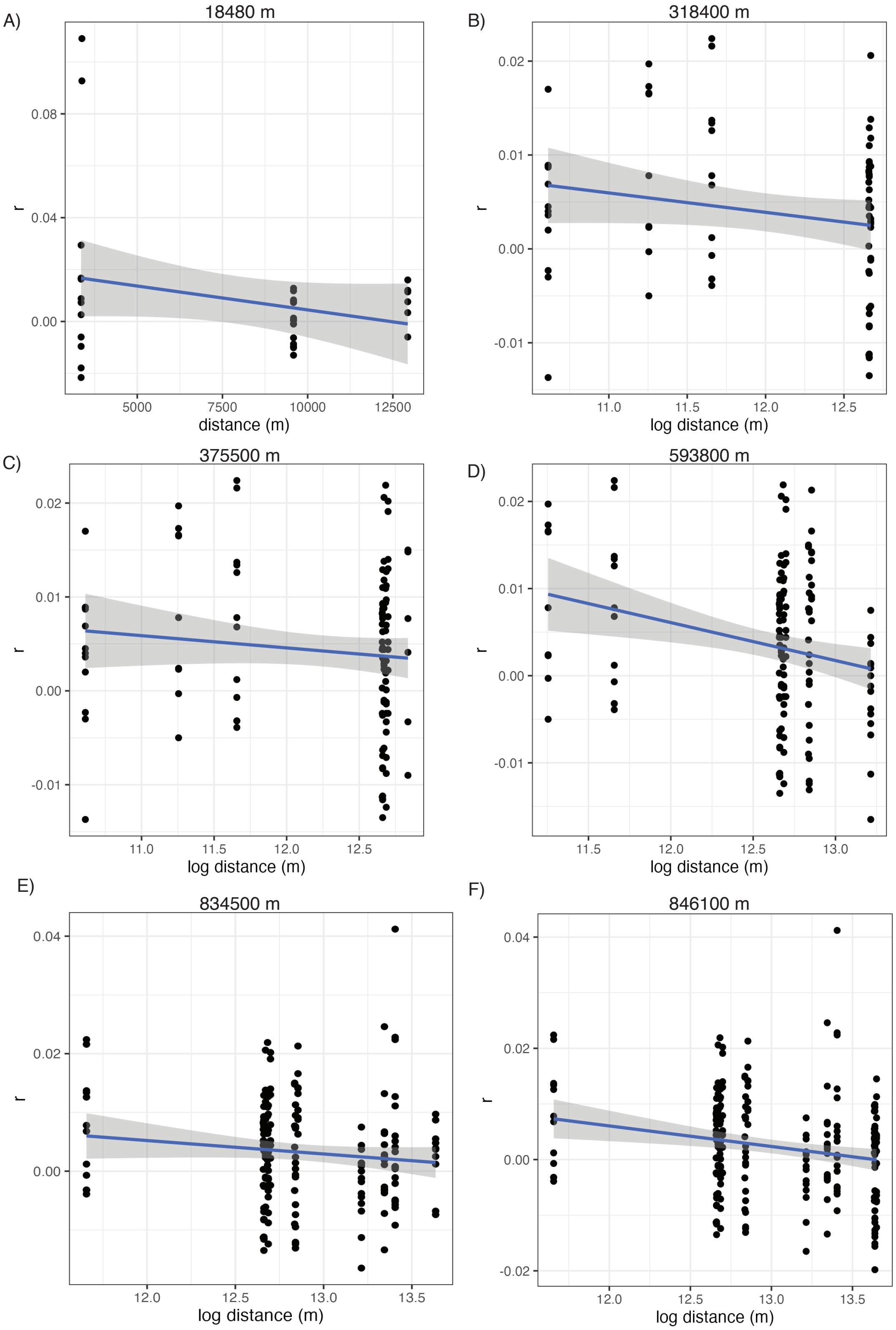



**SF8.** *Isolation-by-distance plots with significant slope estimates of 2-pmea.voolstra-no-clones dataset from Voolstra et al., (2023) across six different distance intervals. Each distance interval is the maximum distance of the regression with the minimum being the maximum distance divided by ten. The regressions were performed in SPAGeDi using loiselle’s kinship as the genetic metric.*

### 4. Estimating $N_e$ and $D_e$

Effective population size ($N_e$) was estimated for each group of individuals (Section 2.4) using the linkage disequilibrium method with NeEstimator v2.1 (Do et al., 2014). Estimates were calculated for all groups containing ≥10 individuals and across a series of minor allele frequency thresholds (no filter, singletons, 0.01, 0.02, 0.03, 0.04 and 0.05). The appropriate threshold was selected based on the number of sampled individuals following Waples & Do (2010): for $S > 100$: $p = 0.1$, for $S > 25$: $p = 0.02$, for $S < 25$: $1/(2S) < p < 1/S$. All samples are likely to comprise of mixed-age cohorts, which may be accurate if the number of generation cohorts in the sample is equal to the generation length, however if not, the estimates will be downward biased (Waples et al., 2014).

The central and jack-knifed upper and lower estimates were used in subsequent analyses (see Section 5). If the upper confidence interval was negative, which is common occurrence when sample sizes are low and $N_e$ estimates are high (Marandel et al., 2019), then 10 multiples of the central value were used as the upper limit. Spurious estimates are removed when $N_e$ <10 and where the sampling area (or length, for one-dimensional habitats) was <0.01. These cases occurred when all individuals within group shared the same spatial coordinates, typically correspond to the original “population-level” sampling units in genomic datasets. Although this means that our grouping structure does not align with author sampled groups, this adjustment is necessary to obtain biologically meaningful estimates, as effective density ($D_e$) cannot be calculated when the sampling extent is unknown.

$D_e$ was calculated by dividing each $N_e$ estimate by the corresponding spatial extent, either the areas of sampled individuals (for two-dimensional habitats) or the length of sampled individuals (for one-dimensional habitat). The appropriate measure was chosen according to the determined habitat dimensionality (Section 2.3.2).

In SF9, four estimates of $N_e$ were available from windows (18480 m, 593800 m, 846100 m and 7060222 m). The second window (318400 m) was excluded because the estimates were infinite (windows from SF5 and SF6). The areas the $N_e$ estimates are divided by to calculate $D_e$ are shown on the x-axis (SF9). Given that $N_e$ decreased in the last window it is likely that the window covers too large an extent (also determined in SF6 where $F_{IS}$ increases), but this estimate is kept for demonstration in the following section. We call these estimates as $N_e$ as we have not yet determined if they equate to $N_n$ as in Section 5.1.

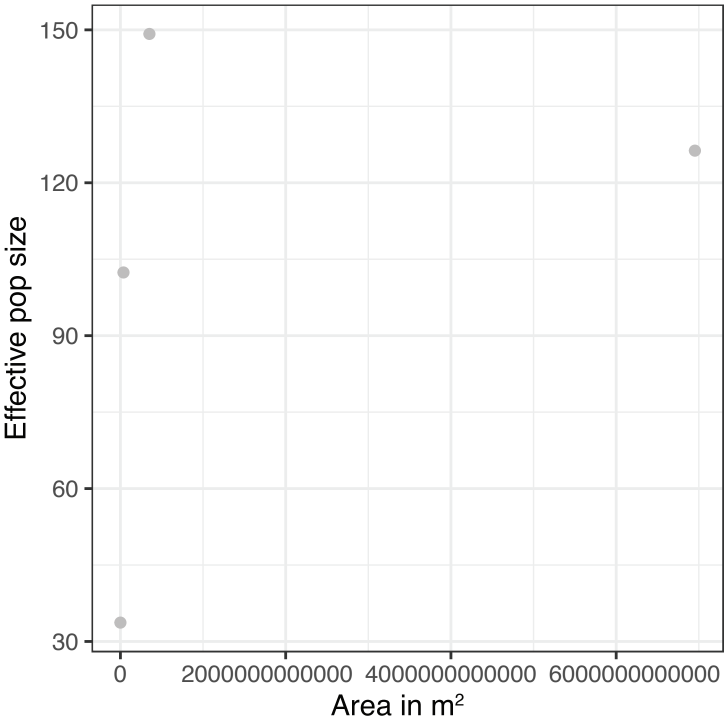


**Figure S9.** *Effective population size estimated at each window. Effective population size increases up to ~150 with increasing distances then reduces at a much larger distance. $N_e$ should increase as the area increases however if the Wahlund effect inflates linkage disequilibrium ne is downwardly biased.*

### 5. Estimating σ

Having estimated $Sp$, $N_e$, and $D_e$ in the previous sections, we next derived the dispersal distance ($\sigma$), which represents the standard deviation of parent-offspring dispersal events given a normally distributed dispersal kernel with mean at zero (although other dispersal functions can be applied, Broquet & Petit, 2009). Dispersal distance was calculated following Vekemans & Hardy (2004) as:

$$\sigma = \sqrt[2]{\frac{1}{4\pi D_e Sp}} \qquad \text{eq. 3}$$

Where $Sp$ is the slope of the Isolation-by-Distance regression (Section 3) and $D_e$ is the effective density (the effective population size per unit area or length; Section 4).

#### 5.1 Find equilibrium σ

Estimates of $\sigma$ were derived by pairing every $D_e$ estimate with each $Sp$ estimate. Each resulting combination was then evaluated according to two equilibrium criteria:

i) Regression scale equilibrium: The spatial scale over which the regression was performed should be between minimum $\sigma$ and maximum $10\sigma$ to $50\sigma$.

ii) Neighbourhood scale equilibrium: The habitat extent (length or area, depending on dimensionality) should approximate the expected neighbourhood size, $4\pi\sigma^2$ for two-dimensional habitats or $2\sqrt{\pi}\sigma$ for one-dimensional habitats.

We refer to these as “equilibrium scales” because these are where migration-drift equilibrium for the regression (see Hardy & Vekemans, 1999) and genetic homogeneity for $N_e$ (see Neel et al., 2013) are most likely met. While equilibrium rarely exists in natural populations, applying these criteria reduces bias in $\sigma$ estimation.

Each $\sigma$ estimate was classified into reliability tiers by spatial scale: a) “gold” is where both regression and neighbourhood criteria for equilibria are satisfied, b) “silver” confirms only to the regression scale, and c) “bronze” satisfy both criteria but use census density ($D_c$) instead of effective density.

In SF10, from pairing the four $D_e$ estimates and five *Sp* estimates resulting in 20 $\sigma$ estimates, five combinations were in gold equilibrium ranging from 80 – 222 km. In the top row, the $\sigma$ values were unrealistically large (>1000 km), which came from the $N_e$ estimate of 126 divided over an excessive magnitude (6952975 $km^2$). In such estimates, while $N_e$ was estimated from a habitat extent (magnitude) equivalent to the neighbourhood area the spatial scale for the regression was not measured at an adequate spatial scale and therefore none were in the three tiers of equilibrium.

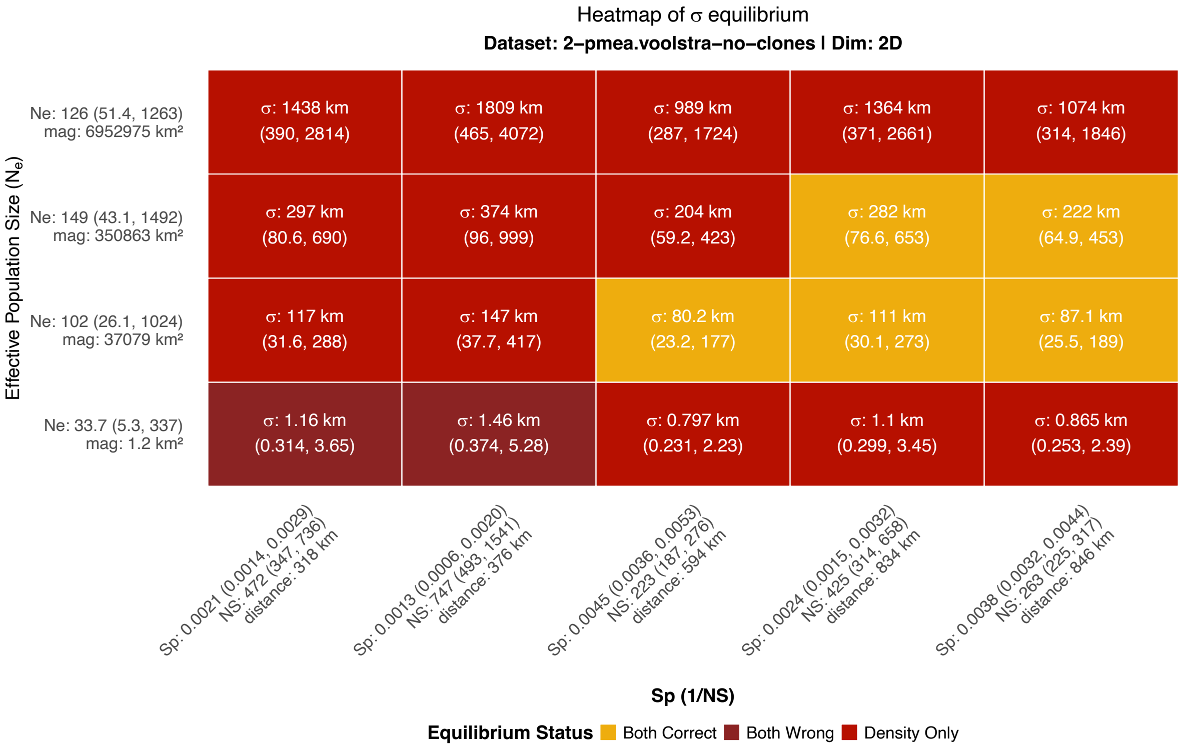


**SF10.** *Heatmap of $\sigma$ equilibrium values. Four $D_e$ estimates were evaluated with five Sp estimates at various spatial scales to estimate $\sigma$. There were five instances of gold equilibrium and no instances of silver equilibrium.*

In cases where multiple *Sp*-$D_e$ combinations met the highest reliability criteria (as in SF10), all the associated *Sp*, $N_n$ and $D_e$ estimates were retained for subsequent analyses. These multiple values were subsequently used to build concatenated error distributions that represent the uncertainty across spatial scales and the data quality (Section 5.2).

#### 5.2 Propagating error in measures

To incorporate uncertainty in both $N_n$ and *Sp,* distributions were simulated using the jack-knifed central, and upper and lower confidence intervals (following Prata et al., 2024 similar methods to Pinsky et al., 2017). All distributions were simulated using the “rethinking” R package.

For $N_n$, a gamma distribution was used on central, upper and lower confidence intervals using the jack-knifing method because the NeEstimator software does not return the full distribution. This distribution appropriately represents $N_e$ uncertainty because estimates are strictly positive and often right skewed, with longer upper tails. The gamma form closely mirrors the asymmetry of $N_e$ confidence intervals similar to the chi-squared distribution used previously (e.g., Pinsky et al., 2017).

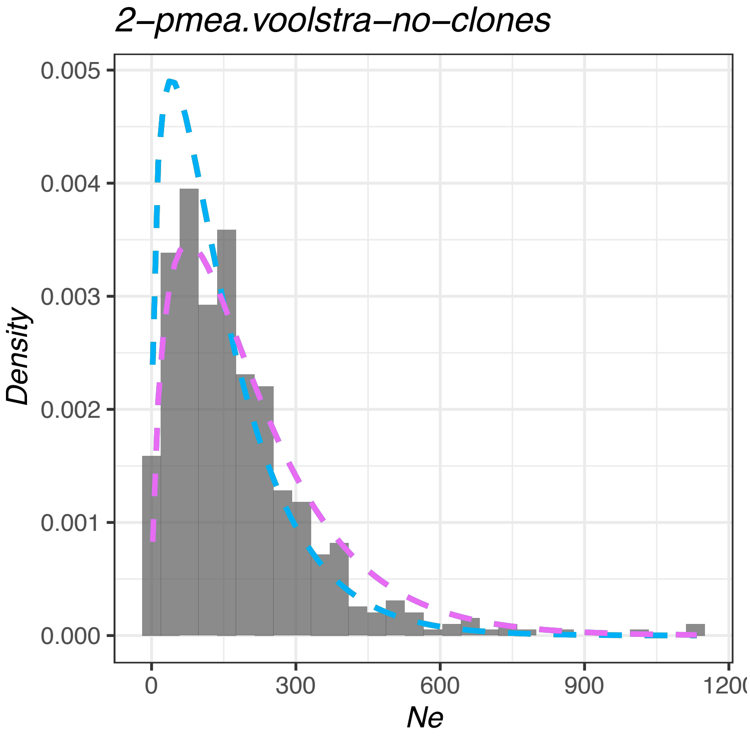


**Figure S11.** Combined gamma distributions of local effective population size ($N_n$) for 2-pmea.voolstra-no-clones. There are two distributions are there were two valid $N_n$ estimates.

For *Sp* (slope), a log-normal distribution was simulated using the central, upper and lower values obtained from SPaGeDi using the jack-knifing method. Although regression slopes are normally distributed under ideal conditions, small or near-zero values can yield biologically implausible negative inferences. The log-normal distribution ensures positivity and better captures the skewed uncertainty observed in empirical slope estimates. Alternative normal-based approaches (e.g., truncating negative values) produced unrealistically large neighbourhood sizes that were inconsistent with the initially observed uncertainty around *Sp*.

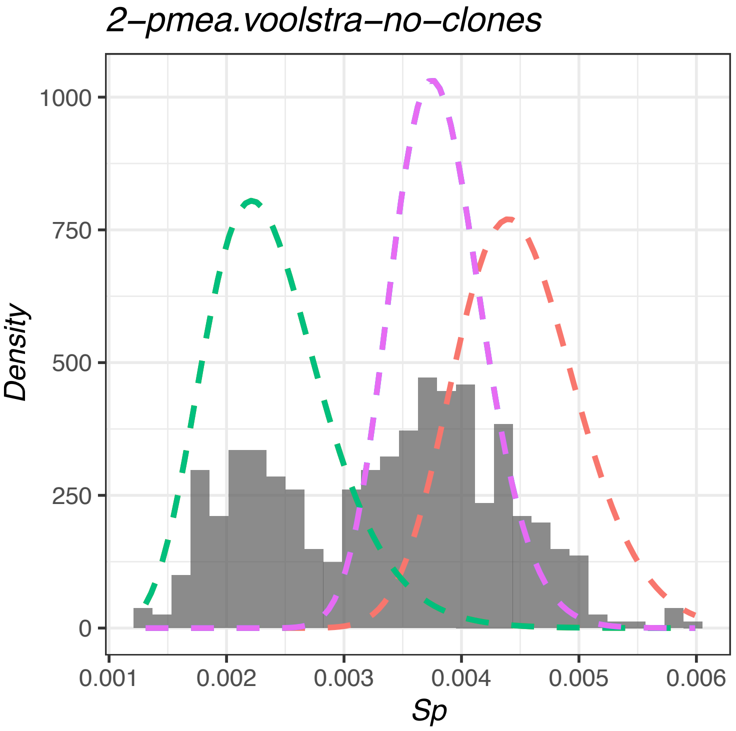


**Figure S12.** Combined log-normal distributions of *Sp* for 2-pmea.voolstra-no-clones. There are three distributions as there were three valid *Sp* estimates.

Finally, the resampled $N_e$ and *Sp* distributions were used to generate a joint probability distribution of dispersal distance ($\sigma$) by pairing every value using the eq. 3, thereby integrating uncertainty across both parameters and their multiple estimates.

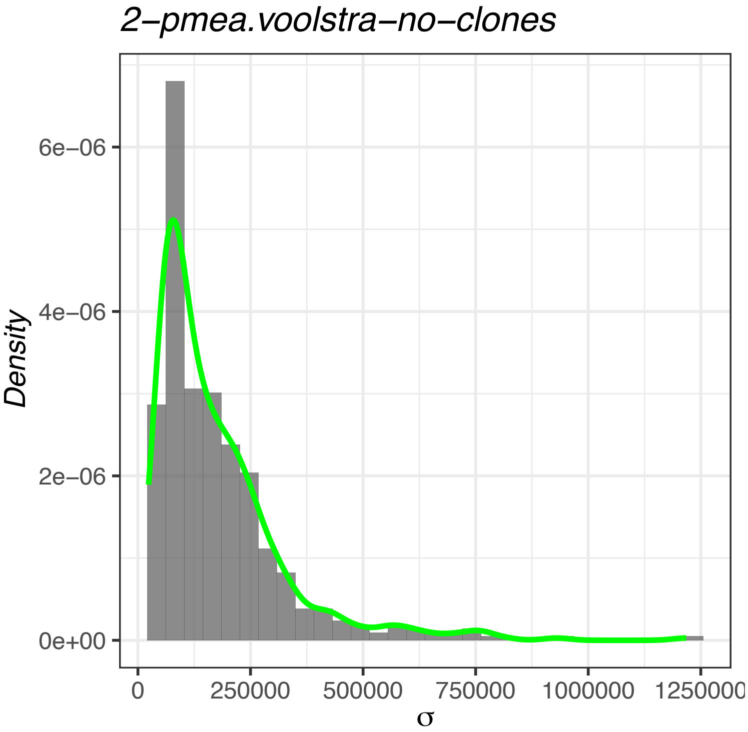


**Figure S13.** The joint probability distribution of $\sigma$ for 2-pmea.voolstra-no-clones created from evaluating $\sigma$ from the $N_n$ and *Sp* distributions.

#### 6. Reproductive trait correlations with dispersal distance and effective population size

To test the predictive power of coral reproductive traits on dispersal distance and effective population size we collected trait information for each species and conducted phylogenetic Bayesian mixed-effect models. Trait data for each named species were gathered from various sources following a literature search and elicitation of expert knowledge (see ST2). These included reproductive mode (brooder, spawner, or mixed), sexual mode (hermaphroditic or gonochoric) and egg size for spawners. Egg size measurements were of the diameter of the egg and measured when mature or spawned eggs and the mean across multiple estimates (see references in ST2 for specific details). For egg size measurements we preferentially chose estimates that there were measured consistently from spawned eggs. We tried to get at least two references for each reproductive trait measure for reliability.

**ST2**. Reproductive trait data for each coral species used in the Bayesian mixed effect models and their associated references.

| Species | RM | RM ref | SM | SM ref | ES | ES used | ES ref |
|---|---|---|---|---|---|---|---|
| *Corallium japonicum* | B | Nonaka et al (2015) | G | Nonaka et al (2015) | - | - | - |
| *Corallium rumbrum* | B | Pratlong et al (2017) | G | Pratlong et al (2017) | - | - | - |
| *Heliopora coerulea* | B | Babcock (1990) | G | Babcock (1990) | - | | - |
| *Isopora brueggemanni* | B | Baird et al (2009), Foster & Gilmour 2018, Gilmour (unpublished) | H | Baird et al (2009), Foster & Gilmour (2018), Gilmour (unpublished) | - | **-** | - |
| *Stylophora pistillata* | B | Baird et al (2009), Gilmour (unpublished) | H | Baird et al (2009), Gilmour (unpublished) | - | | - |
| *Agaricia agaricites* | B | Harrison and Wallace (1990), Harrison (2011) | M | Harrison (2011) | - | - | - |
| *Agaricia humilis* | B | Harrison (2011) | M | Harrison (2011) | - | | - |
| *Porites asteroides* | B | Chornesky & Peters (1987),Vollmer (2018) | M | Harrison (2011) | - | | - |
| *Pocillopora acuta* | M | Baird et al (2009) | H | Baird et al (2009) | - | | - |
| *Pocillopora damicornis* | M | Baird et al (2009), Thomas et al (2014) | H | Baird et al (2009), Thomas et al (2014) | - | | - |
| *Oculina patagonica* | S | Shemesh et al (2024) | G | Shemesh et al (2024) | 100 | 100 | Shemesh et al (2024) |
| *Pachyseris speciosa* | S | Baird et al (2009) | G | Baird et al (2009) | **368**, 314 | 341 | **Babcock et al (2003)**, Trait database ref: Dai et al (1992) |
| *Porites lobata* | S | Baird et al (2009), Harrison & Wallace (1990) | G | Baird et al (2009), Harrison & Wallace (1990) | **208**, 248 | 228 | **Trait database ref: Dai et al (1992)**, Bennet et al (2024) |
| *Stephanocoenia intersepta* | S | Lueg et al (2012) | G | Lueg et al (2012) | 319 | 319 | Lueg et al (2012) |
| *Millepora cf. platyphylla* | S | Bourmaud et al (2013) | G | Bourmaud et al (2013) | - | | - |
| *Acropora aspera* | S | Baird et al (2009) | H | Baird et al (2009) | 542.25 | 542 | Trait database ref: Simpson (1985) |
| *Acropora digitifera* | S | Baird et al (2009), Gilmour et al (2016), Gilmour (unpublished), Figueiredo (2026) | H | Baird et al (2009), Gilmour et al. 2016, Gilmour (unpublished), Figueiredo et al (2026) | **496,** 500**,** *521* | **511** | **Trait database**, Gilmour et al 2016; Gilmour unpublished, *Figueiredo et al (2026)* |
| *Acropora kenti (formally A. tenuis)* | S | Baird et al (2009), Gilmour et al (2016), Gilmour (unpublished) | H | Baird et al (2009), Gilmour et al. 2016, Gilmour (unpublished) | **482,** 521**,** *602* | **562** | **Trait database**, Gilmour et al 2016; Gilmour unpublished, *Figueiredo et al (2026)* |
| *Acropora millepora* | S | Baird et al (2009), Gilmour et al (2016), Gilmour (unpublished) | H | Baird et al (2009), Gilmour et al. 2016, Gilmour (unpublished) | **570,** 549 / 653**,** *540* | **578** | **Trait database**, Gilmour et al. 2009, Gilmour (unpublished) (cf. spicifera), *Figueiredo et al (2026)* |
| *Acropora spathulata* | S | Baird et al (2009) | H | Baird et al (2009) | 595 | 595 | Trait database ref: Baird et al (2009) |
| *Montastrea cavernosa* | S | Baird et al (2009) | H | Baird et al (2009) | **348,** 350 | **349** | **Trait database ref: Szmant (1991)**, Harrison & Wallace (1990) |
| *Pocillopora meandrina* | M | Harrison (2011) | H | Harrison (2011) | **280,** 380 | **380** | **Trait database**, Gilmour (unpublished) |
| *Pocillopora verrucosa* | M | Baird et al (2009), Harrison (2011), Harrison and Wallace (1990) | H | Baird et al (2009) | **148**, 345 | 345 | **Trait database ref: Fadlallah (1985)**, Kruger & Schleyer (1998) |
| *Paramuricea biscaya* | U | - | U | - | - | - | - |
| *Agaricia fragilis* | U | - | U | - | - | **-** | - |

RM: reproductive mode, B: brooder, S: spawner, M: mixed, U: unknown
SM: sexual mode, H: hermaphrodite, G: gonochore, M: mixed, U: unknown
ES: egg size - the diameter of the egg when mature in μm.

We conducted Bayesian phylogenetic mixed-effect models using the ‘brms’ package (Bürkner, 2017) in R while accounting for phylogenetic relationships among species. Because there were occasionally multiple datasets of different taxa within the same nominal species or from different studies, we either selected the most appropriate estimate (i.e., genome wide estimate vs. microsatellite) or arbitrarily chose one estimate (estimates were similar) to retain one representative per nominal species. We excluded species with unknown reproductive mode, sexual system, or egg size data, when testing relationships between reproductive traits and the response parameters resulting in a final dataset of coral species with complete trait information (n = 15). For examining the relationship between $N_n$ and $\sigma$, however, all samples were included (n = 21). Phylogenetic relationships were reconstructed using the Open Tree of Life (Hinchliff et al., 2015) using the ‘rotl’ package (Michonneau et al., 2016). Species names were resolved using the Taxonomic Name Resolution Service (TNRS) and phylogenetic trees were construction with branch lengths computed using Grafen’s method (Grafen, 1989) and converted to ultrametric trees using the *chronos()* function. Principal Component Analysis (PCA) was performed on log-transformed egg size, reproductive mode and sexual mode to reduce dimensionality and PC1 and PC2 were used as predictors in two models. The response variables, $N_n$ and $\sigma$, were all log-transformed for normality. We fitted 13 hierarchical Bayesian models (ST3).

**ST3.** *Model formula for the Bayesian Phylogenetic mixed-effect models testing the predictive power of reproductive traits on dispersal distance and local effective population size. Model 3 is assessing the variation explained by local effective population size on dispersal distance.*

| Model | Formula |
| --- | --- |
| 1 | Dispersal distance ~ PC1 + PC2 + phylogeny |
| 2 | Effective population size ~ PC1 + PC2 + phylogeny |
| 3 | Dispersal distance ~ Effective population size + phylogeny |
| 4 | Dispersal distance ~ Reproductive mode + phylogeny |
| 5 | Dispersal distance ~ Reproductive mode * Sexual mode + phylogeny |
| 6 | Effective population size ~ Reproductive mode + phylogeny |
| 7 | Effective population size ~ Reproductive mode * Sexual mode + phylogeny |
| 8 (S1) | Spawner dispersal ~ Egg size + phylogeny |
| 9 (S2) | Spawner Ne ~ Egg size + phylogeny |
| 10 (S3) | Spawner dispersal ~ Sexual mode + phylogeny |
| 11 (S4) | Spawner Ne ~ Sexual mode + phylogeny |
| 12 (B1) | Brooder dispersal ~ Sexual mode + phylogeny |
| 13 (B2) | Brooder Ne ~ Sexual mode + phylogeny |

All models included phylogenetic random effects using the phylogenetic covariance matrix (1|gr(animal, cov = phylo_cor)), where phylogenetic relationship were modelled as Gaussian processes. We used weakly informative priors: intercepts with Normal(0,10), fixed effects with Normal(0,5) for main effects and Normal(0,3) for interactions, standard deviations as Exponential(1) and residual variance as Exponential(1). Models were fit using Hamiltonian Monte Carlo sampling with 4 chains, 4,000 iterations per chain (2,000 warm up), and diagnostic parameters: adapt_delta = 0.95 and max_treedepth = 12 to ensure adequate sampling. For models showing convergence issues (interaction models and separate spawner and brooder models), we increased iterations up to 6,000 (3,000 warm up) and adapt_delta to 0.99. Convergence was assess using Rhat values (< 1.01) and visual inspection of trace plots.

Model performance was evaluated using leave-one-out cross validation (LOO-CV; Vehtari et al., 2017) implemented in the ‘loo’ package. Models were ranked by LOO information criterion (LOOIC), with lower values indicating better performance. Posterior predictive checks were performed to assess model adequacy by comparing observed data to posterior predictions. Phylogenetic heritability ($h^2$phylo) was calculated as the proportion of variance explained by phylogenetic effects. Parameter estimates represent log-scale effects. We considered effects significant when 95% credible intervals excluded zero. All analysis were conducted in R using R version 4.3.1.

#### 7. Extrapolating connectivity across the oceans

We used one species from each reproductive mode to visualise connectivity across reef networks. Each species median $\sigma$ value was used to create Laplacian dispersal kernels following equation 4 (Broquet & Petit, 2009).

$$P(d) = \frac{1}{\sigma\sqrt[2]{2}}\exp(-\frac{\sqrt[2]{2x}}{\sigma}) \qquad \text{eq 4.}$$

The 0.5 and 0.95 quantiles of the kernels were selected for each species where 0.5 represents frequent dispersal encompassing area of ecological connectivity and the 0.95 distance represents rare dispersal events representing evolutionary connectivity.

Reef extent polygons for the Great Barrier Reef were downloaded from the Allen Coral Atlas (Coral Allen Atlas, 2022) in geographic coordinates (WGS84, EPSG:4326) and reprojected to GDA2020 / MGA Zone 55 (EPSG:7855) to enable distance-based operations in metres. Circular buffer polygons were generated around each reef extent at the two dispersal distances derived from the kernels above.

A spatial network was then constructed in Python (v3.9.6; GeoPandas v1.0.1, NetworkX v3.2.1, Shapely v2.0.7) using the reef extents as nodes and dispersal-based overlap as edges. An edge was added between two reefs when one reef fell within the buffer polygon of the other. Connected components of the resulting graph were identified to delineate discrete connectivity groups. All maps were produced in QGIS v3.44.7. We chose only to visualise spawner ecological connectivity against brooder ecological and evolutionary connectivity because the spawner evolutionary connectivity essentially made one large network and did not add more detail of reef configurations than already present in the ecological connectivity network.

### 8. Supplementary Results

**ST4.** *Dataset specific results. Distance intervals refer to distances used for IbD slope estimated and windows refer to Ne estimation spatial windows. Slope is the distance intervals where the slope was significant. The autocorr (autocorrelation) pattern is where r = 0 (in log-scale when 2D) and FIS/Ne pattern is where the Wahlund effect is affecting some estimates. See github for full analysis summaries.*

| # | Accepted Species | Taxa (dataset codenames) | Distance intervals (m) | Distance interval dimensions | Windows | Distance intervals for slope (m) | Autocorr pattern | Window intervals for $N_e$ | $F_{IS}/N_e$ pattern | Silver estimates | Gold estimates |
|---|---|---|---|---|---|---|---|---|---|---|---|
| 1 | *Porites lobata* | 1-2-plob.voolstra | 6484;12970;316400;376900;384100;838200;849278 | 1d;1d;1d;1d;2d;2d;2d | 384100;849278 | 12970 | - | 384100;849278 | none | - | - |
| 2 | *Agaricia fragilis* | 1-afra.bongaerts | 18500;19860;24440;24444 | 1d;1d;1d;2d | 18500;24444 | 18500;19860;24440;24444 | - | 18500;24444 | none | - | 1 estimate; Sigma = 3366.27; Ne = 33.7; Window = 296.51 km2; Distance = 24444 |
| 3 | *Montastrea cavernosa* | 1-mcav-cuba.sturm | 288700;485900;551800;760100;923337 | 2d;2d;2d;2d;2d | 923337 | 288700;485900;551800;760100;923337 | - | 923337 | none | - | - |
| 4 | *Pocillopora acuta* | 1-pac.afiq-rosli | 4850;7727;8231;9556;12100;12390;15019 | 2d;2d;2d;2d;2d;2d;2d | 15019 | none | -2.95 | 15019 | none | - | - |
| 5 | *Porites lobata* | 1-plob.voolstra | 14410;18900;34990;45890;77530;501700;512300;522300;530100;534400;2197000;2761000;5914000;7984000;9674000;10200000;10210000;10250000;14440000;14461185 | 1d;1d;1d;2d;2d;2d;2d;2d;2d;2d;2d;2d;2d;2d;2d;2d;2d;2d;2d;2d | 534400;2197000;2761000;5914000;9674000;14440000;14461185 | 14410;18900;512300;522300;530100;534400;2761000;5914000;7984000;9674000;10200000;10210000;10250000;14440000;14461185 | all_significant | 534400;2197000;2761000;5914000;9674000;14440000;14461185 | none | - | - |
| 6 | *Pocillopora meandrina* | 1-pmea.voolstra | 2443;12090;12660;14200;18660;1609000;3082000;4359000;4371000;4374626 | 1d;1d;1d;1d;2d;2d;2d;2d;2d;1d | 18660;3082000;4359000;4374626 | 2443;12660;14200;18660;1609000;4359000;4371000;4374626 | 6.95 | 18660;3082000;4359000;4374626 | none | - | - |
| 7 | *Porites lobata* | 1-por.afiq-rosli-no-clones | 5266;8231;9556;9944;12100;14750;22090 | 2d;2d;2d;2d;2d;2d;2d | 3305;5266;8231;14750;22090;34768 | 5266;8231;9556;9944;12100;14750;22090 | - | 3305;5266;8231;14750;22090;34768 | none | - | 5 estimates; Sigma = 5726.54; (3878.76 - 8373.57); Ne = 289.34; (104.6 - 412.5); Window = 252.01 km2; (108.04 - |

| | | | | | | | | | | | |
|---|---|---|---|---|---|---|---|---|---|---|---|
| | | | | | | | | | | | 347.98); Distance = 17156; (12100 - 22090) |
| 8 | *Paramuricea biscaya* | 1.galaska | 56.59;12890;12900;13150;30280;30300 | 2d;2d;2d;2d;2d;2d | 23.2;82.03;121.4;371.3;13150;30300;340185 | 56.59;30280;30300 | 2.56 | 23.2;82.03;121.4;371.3;13150;30300;340185 | 100 | - | 4 estimates; Sigma = 951.9; (16.39 - 3344.17); Ne = 171.7; (66.2 - 344); Window = 29.56 km2; (0 - 114.26); Distance = 15178.3; (56.59 - 30300) |
| 9 | *Agaricia fragilis* | 2-afra.bongaerts | 18190;19860;27969 | 2d;1d;2d | 1395;1646;4378;13570;19860;27969 | 18190;19860;27969 | -1.33 | 1395;1646;4378;13570;19860;27969 | 1646 | - | 4 estimates; Sigma = 1360.73; (879.08 - 1912.07); Ne = 123.4; (119.6 - 127.2); Window = 19.21 km2; (8.46 - 29.95); Distance = 23079.5; (18190 - 27969) |
| 10 | *Montastrea cavernosa* | 2-mcav-cuba.sturm | 209400;257600;346200;733700;923337 | 1d;1d;2d;2d;2d | 209400;346200;733700;923337 | 209400;257600;346200;733700;923337 | 12.66 | 209400;346200;733700;923337 | none | - | - |
| 11 | *Millepora cf. platyphylla* | 2-mill.voolstra | 13490;14520;46250;2453000 | 2d;2d;2d;2d | 500300;1426000;4132000;7073000;9668102 | 13490;14520;46250;2453000 | 10.43 | 500300;1426000;4132000;7073000;9668102 | none | 2 estimates; Sigma = 101668.03; (81833.5 - 121502.57); Ne = 13.85; (11.4 - 16.3); Window = 12636.94 km2; (6087.1 - 19186.78); Distance = 2453000; (2453000 - 2453000) | - |
| 12 | *Pocillopora acuta* | 2-pac.afiq-rosli | 3390;4716;5998;8231;9556;10980;11580;13730;13735 | 1d;1d;1d;2d;2d;2d;2d;2d;2d | 8231;13735 | 3390;4716;8231;9556;10980;11580;13730;13735 | - | 8231;13735 | none | - | - |
| 13 | *Pocillopora meandrina* | 2-pmea.voolstra-no-clones | 18480;318400;375500;593800;834500;846100 | 1d;2d;2d;2d;2d;2d | 18480;318400;593800;846100;7060222 | 18480;318400;375500;593800;834500;846100 | 9.25 | 18480;318400;593800;846100;7060222 | none | - | 5 estimates; Sigma = 156385.71; (80205.88 - 281982.5); Ne = 121.12; (102.4 - 149.2); Window = 162592.49 km2; (37078.51 - 350863.47); Distance = 791000; (593800 - 846100) |
| 14 | *Porites lobata* | 2-por.afiq-rosli-no-clones | 4850;7597;8571;9944;11790;12390;19460;25600;34768 | 2d;2d;2d;2d;2d;2d;2d;2d;2d | 4850;8571;19460;34768 | 4850;7597;8571;9944;11790;12390;19460;25600 | - | 4850;8571;19460;34768 | none | - | - |
| 15 | *Paramuricea biscaya* | 2.galaska | 36.84;51.75;554.4;639.9;674.1;92270;328200;572200;640600;640710 | 2d;2d;2d;2d;2d;2d;1d;1d;1d;2d | 36.84;51.75;99.19;145.5;194.3;554.4;674.1;91690;328200;640710 | 36.84;51.75;554.4;639.9;674.1;92270;328200;572200;640600;640710 | - | 36.84;51.75;99.19;145.5;194.3;554.4;674.1;91690;328200;640710 | 75 | - | 19 estimates; Sigma = 5496.49; (13.61 - 64942.79); Ne = 551.29; (180.3 - 1311.2); Window = 2690.83 km2; (0 - 48961.38); Distance = |

| | | | | | | | | | | | |
|---|---|---|---|---|---|---|---|---|---|---|---|
| | | | | | | | | | | | 116086.86; (36.84 - 640710) |
| 16 | *Montastrea cavernosa* | 2.sturm | 21770;133100;143487 | 1d;1d;2d | 21770;143487 | 21770 | - | 21770;143487 | none | - | - |
| 17 | *Pocillopora acuta* | 3-pac.afiq-rosli-no-clones | 4850;8571;11580;12100;15019 | 1d;2d;2d;2d;2d | 4850;8571;15019 | 4850;8571;11580;12100;15019 | - | 4850;8571;15019 | none | - | - |
| 18 | *Porites lobata* | 3-plob.voolstra | 590.5;2437;3095;4925;5272;8009;12060;13100;14160;14710;20400;1606000;2694000;4358000;6377000;9679000;10700000;12240000;12250000;12260000;12260566 | 1d;1d;1d;2d;2d;2d;2d;2d;2d;2d;2d;2d;1d;1d;1d;1d;1d;1d;1d;1d;2d | 14710;1606000;2694000;9679000;12240000;12260566 | 3095;4925;5272;8009;13100;14160;14710;20400;1606000;2694000;4358000;6377000;9679000;10700000;12240000;12250000;12260000;12260566 | all_significant | 14710;1606000;2694000;9679000;12240000;12260566 | 2694000 | - | - |
| 19 | *Pocillopora meandrina* | 3-pmea.voolstra | 14540;1078000;1081000;1089000;1676000;2752403 | 1d;2d;2d;2d;1d;1d | 1676000;2752403 | none | 9.23 | 1676000;2752403 | none | - | - |
| 20 | *Porites lobata* | 3-por.afiq-rosli-no-clones | 4850;5266;8231;9556;11580;12100;12390;17530;29598 | 2d;2d;2d;2d;2d;2d;2d;2d;2d | 3518;4850;8231;17530;29598 | 4850;5266;8231;9556;11580;12100;12390;17530;29598 | - | 3518;4850;8231;17530;29598 | none | 2 estimates; Sigma = 2374.88; (1205.43 - 3544.33); Ne = 39.6; (39.6 - 39.6); Window = 12.38 km2; (12.38 - 12.38); Distance = 20589; (11580 - 29598) | - |
| 21 | *Montastrea cavernosa* | 3.sturm | 9599;14630;15900;17300;21770;125100;129900;138600;139500 | 1d;1d;1d;1d;2d;2d;2d;2d;2d | 40.35;4052;6692;9599;21770;143487 | 9599;14630;15900;17300;21770;125100;129900;138600;139500 | 7.88 | 40.35;4052;6692;9599;21770;143487 | 9599 | 5 estimates; Sigma = 8520.64; (658.81 - 10842.89); Ne = 137.68; (29.2 - 164.8); Window = 205.77 km2; (1.08 - 256.94); Distance = 110974; (21770 - 139500) | - |
| 22 | *Pocillopora meandrina* | 4-pmea.voolstra | 16060;1100000;1400000;6385000;7191000;7196592 | 2d;1d;1d;2d;2d;1d | 6385000;7196592 | 1100000;1400000;6385000;7191000;7196592 | - | 6385000;7196592 | none | - | - |
| 23 | *Pocillopora meandrina* | 5-pmea.voolstra | 18890;34690;45940;511900;523400;529700;534000;1365000;1409000;5894000;6389000;8015235 | 1d;1d;1d;2d;2d;2d;1d;1d;1d;2d;2d;2d | 534000;5894000;8015235 | 34690;523400;529700;534000;1365000;1409000;5894000;6389000;8015235 | - | 534000;5894000;8015235 | none | - | - |
| 24 | *Agaricia agaricites* | aa1.prata | 17.42;21.62;29.91 | 2d;2d;2d | 29.91;17830;25040;42905 | 17.42;21.62;29.91 | 2.97 | 29.91;17830;25040;42905 | none | - | 3 estimates; Sigma = 6.05; (3.85 - 9.4); Ne = 16.9; (16.1 - 18.5); Window = 0 km2; (0 - 0); Distance = 27.15; (21.62 - 29.91) |

| | | | | | | | | | | | |
|---|---|---|---|---|---|---|---|---|---|---|---|
| 25 | *Agaricia agaricites* | aa2.prata | 18.48;20.53;27.67;53.41 | 2d;2d;2d;2d | 2.295;3.887;5.895;7.923;9.995;14.62;18.48;20.53;27.67;53.41;13690;31500;42905 | 18.48;20.53;27.67;53.41 | all_significant | 2.295;3.887;5.895;7.923;9.995;14.62;18.48;20.53;27.67;53.41;13690;31500;42905 | 31500 | - | 84 estimates; Sigma = 4.23; (0.68 - 36.59); Ne = 231.26; (26.5 - 782.1); Window = 0 km2; (0 - 0); Distance = 31.38; (18.48 - 53.41) |
| 26 | *Acropora digitifera* | adig.zhang | 418800;465600;517200;728900 | 1d;1d;1d;1d | 59190;79180;418800;517200;820325 | 418800;465600;517200;728900 | 12.64 | 59190;79180;418800;517200;820325 | 517200 | 8 estimates; Sigma = 34425.4; (8340.76 - 72903.34); Ne = 1425.65; (295.6 - 2546.3); Window = 326.41 km; (98.77 - 819.77); Distance = 571387.5; (418800 - 728900) | - |
| 27 | *Agaricia humilis* | ah1.prata | 47.3;55.03 | 2d;2d | 47.3;55.03;31500;42900 | 47.3;55.03 | 0.69 | 47.3;55.03;31500;42900 | none | - | 6 estimates; Sigma = 6.97; (4.38 - 10.12); Ne = 70; (63.9 - 79.1); Window = 0 km2; (0 - 0); Distance = 51.16; (47.3 - 55.03) |
| 28 | *Agaricia humilis* | ah3.prata | 32.7 | 2d | 31522 | 32.7 | 8.15 | 31522 | none | - | - |
| 29 | *Acorpora aspera* | asp-c.underwood2020-no-clones | 7978;9950;17270;27530;34130;43370;66390 | 2d;2d;2d;2d;2d;2d;2d | 7.014;19.52;64.28;99.57;174.4;427.2;624.1;697.3;7978;9473;9950;17270;27530;34130;332400;340000;463689;64.28;99.57;174.4;427.2;624.1;697.3;7978;9473;9950;17270;27530 | 7978;9950;17270;27530;34130;43370;66390 | 12.77 | 7.014;19.52;64.28;99.57;174.4;427.2;624.1;697.3;7978;9473;9950;17270;27530;34130;332400;340000;463689;64.28;99.57;174.4;427.2;624.1;697.3;7978;9473;9950;17270;27530 | 340000 | 13 estimates; Sigma = 1059.42; (181.67 - 3177); Ne = 746.15; (202.1 - 1289.4); Window = 168.4 km2; (5.06 - 446.85); Distance = 22605.69; (7978 - 66390) | - |
| 30 | *Acropora spathulata* | aspa-g1.denis | 9.991;16.92;24.67;35.54;56.35;99.94;116.1;142.5;248.9;271.8;306.2;1214;1227;1238;1255;1314;19360;24450;37280;81060;97970;160100;255800;301000;466900;534688 | 2d;2d;2d;2d;2d;2d;2d;2d;2d;2d;2d;2d;2d;2d;2d;2d;2d;2d;2d;2d;2d;2d;2d;2d;2d;2d | 6.767;8.37;9.991;16.92;24.67;35.54;56.35;99.94;116.1;142.5;306.2;1214;19360;24450;37280;81060;160100;301000;534688 | 9.991;16.92;24.67;35.54;56.35;99.94;116.1;142.5;248.9;1214;1227;1238;1255;1314;19360;24450;160100;255800;301000;466900;534688 | all_significant | 6.767;8.37;9.991;16.92;24.67;35.54;56.35;99.94;116.1;142.5;306.2;1214;19360;24450;37280;81060;160100;301000;534688 | none | - | - |

| | | | | | | | | | | | |
|---|---|---|---|---|---|---|---|---|---|---|---|
| 31 | *Acropora spathulata* | aspa-g2.denis | 9.913;26.7;43.45;61.58;78.28;99.91;143.1;219.6;339.1;694.2;820;4046;4073;4127;4191;4324;26190;40480;40920;66510;66785 | 2d;2d;2d;2d;2d;2d;2d;2d;2d;2d;2d;2d;2d;2d;2d;2d;2d;1d;1d;1d;1d | 43.45;61.58;78.28;99.91;143.1;219.6;339.1;694.2;820;4324;40480;66785 | 9.913;26.7;43.45;61.58;78.28;99.91;143.1;219.6;339.1;694.2;820;4127;26190;40480;40920;66510;66785 | all_significant | 43.45;61.58;78.28;99.91;143.1;219.6;339.1;694.2;820;4324;40480;66785 | none | - | - |
| 32 | *Acropora spathulata* | aspa-g3.denis | 67070;97940;99120 | 1d;1d;1d | 12.16;21.27;48660;50140;97940;157400;227000;350832 | 67070;97940;99120 | all_significant | 12.16;21.27;48660;50140;97940;157400;227000;350832 | none | 3 estimates; Sigma = 21094.75; (11708.74 - 30600.55); Ne = 28060.7; (28060.7 - 28060.7); Window = 350.42 km; (350.42 - 350.42); Distance = 88043.33; (67070 - 99120) | - |
| 33 | *Acropora spathulata* | aspa-g4.denis | 48290;96620;99160;118800;126000;222500;333979 | 1d;1d;1d;2d;2d;2d;2d | 7745;48290;96620;118800;333979 | 126000;222500 | all_significant | 7745;48290;96620;118800;333979 | none | - | - |
| 34 | *Acropora kenti* | aten-gbr.lukoschek | 21740;34540;51510;65870;99060;286900;450500;648000;733200 | 2d;2d;2d;2d;2d;2d;2d;2d;2d | 28.02;43.45;58.75;75.61;100;113.5;167.5;316.5;741;1000;2033;2909;3770;6810;10000;21740;34540;51510;65870;99060;286900;648000;966500;1646342 | 51510;65870;99060;286900;450500;648000;733200 | - | 28.02;43.45;58.75;75.61;100;113.5;167.5;316.5;741;1000;2033;2909;3770;6810;10000;21740;34540;51510;65870;99060;286900;648000;966500;1646342 | 5 | - | - |
| 35 | *Pachyseris speciosa* | BLU.pachy.bongaerts | 1594;2336;5733;25710;27080;30210;30910;176600;225600;321500;424300;832200;1108000;1239000;1254000;1269000;1594614 | 1d;1d;1d;1d;2d;2d;2d;2d;2d;2d;2d;2d;2d;2d;2d;2d;2d | 1594;5733;27080;30910;176600;321500;832200;1108000;1594614 | 2336;5733;25710;27080;30210;30910;176600;225600;321500;424300;832200;1108000;1239000;1254000;1269000;1594614 | - | 1594;5733;27080;30910;176600;321500;832200;1108000;1594614 | 176600 | - | 57 estimates; Sigma = 38103.26; (886.77 - 150501.7); Ne = 457.11; (130.9 - 977.8); Window = 43133.22 km2; (21.39 - 235583.43); Distance = 812443.05; (30210 - 1594614) |
| 36 | *Isopora brueggemanni* | bruegs.underwood2020-no-clones | 178.8;356.5;459.4;730.8;981.8;4102;5391;8075;9548;18930;29810 | 2d;2d;2d;2d;2d;2d;2d;2d;2d;2d;2d | 3.233;6.511;10;19.38;30.77;43.89;64.68;99.9;178.8;356.5;459.4;730.8;4102;5391;8075;8466;9548;18930;29810;42250;505 | 356.5;459.4;730.8;981.8;4102;5391;8075;9548;18930;29810 | - | 3.233;6.511;10;19.38;30.77;43.89;64.68;99.9;178.8;356.5;459.4;730.8;4102;5391;8075;8466;9548;18930;29810;42250;505 | 18930 | - | 23 estimates; Sigma = 57.95; (5.32 - 352.76); Ne = 56.33; (13.1 - 127.9); Window = 0.18 km2; (0 - 1.64); Distance = 1975.27; (356.5 - 18930) |

| | | | | | | | | | | | |
|---|---|---|---|---|---|---|---|---|---|---|---|
| | | | | | 50;94200;209200;467658 | | | 50;94200;209200;467658 | | | |
| 37 | *Corallium rubrum* | costantini | 0.0581;0.09999;0.1698;0.2544;0.3633;0.5054;1.022;1.135 | 2d;2d;2d;2d;2d;2d;2d;2d | 0.04006;0.0581;0.07326;0.08723;0.09999;0.1698;0.2544;0.3633;0.5054;1.022 | 0.0581;0.09999;0.1698;0.2544;0.3633;0.5054;1.022;1.135 | - | 0.04006;0.0581;0.07326;0.08723;0.09999;0.1698;0.2544;0.3633;0.5054;1.022 | 2 | - | - |
| 38 | *Porites lobata* | DB.rivera | 2905;15470;21250;22360;64390;104700;550400;568700;570600;653677 | 2d;2d;2d;2d;2d;2d;2d;2d;2d;1d | 183.4;850.3;2905;7381;15470;64390;104700;653677 | 2905;15470;64390;104700;550400;568700;570600 | all_significant | 183.4;850.3;2905;7381;15470;64390;104700;653677 | none | - | 17 estimates; Sigma = 23394.02; (284.72 - 126770.2); Ne = 70.91; (17.3 - 99.5); Window = 3935.1 km2; (0.31 - 19839.97); Distance = 349691.18; (15470 - 570600) |
| 39 | *Acropora spathulata* | denis | 285400;467700;722200;983400;1214000;1397000;1886000;2120000;2377476 | 2d;2d;2d;2d;2d;2d;2d;2d;2d | 9.997;17.15;25.11;36.66;58.56;99.94;123.1;165.5;259.8;820.2;4081;7753;21060;29990;40760;81020;188600;285400;467700;722200;983400;1886000;2377476 | 285400;467700;722200;983400;1214000;1397000;1886000;2120000;2377476 | all_significant | 9.997;17.15;25.11;36.66;58.56;99.94;123.1;165.5;259.8;820.2;4081;7753;21060;29990;40760;81020;188600;285400;467700;722200;983400;1886000;2377476 | 56 | - | 2 estimates; Sigma = 119714.49; (112908.95 - 126520.03); Ne = 2262.7; (2262.7 - 2262.7); Window = 280232.61 km2; (280232.61 - 280232.61); Distance = 852800; (722200 - 983400) |
| 40 | *Pocillopora damicornis* | gorospe2016 | 19.09;23.46;47 | 2d;2d;2d | 0.6083;0.7566;0.886;4.15;6.01;7.517;8.809;10;12.79;15.7;19.09;23.46;47 | 19.09;23.46;47 | - | 0.6083;0.7566;0.886;4.15;6.01;7.517;8.809;10;12.79;15.7;19.09;23.46;47 | 7 | - | - |
| 41 | *Porites asteroides* | green.shilling | 27320;41680;54960;83880;109614 | 1d;1d;1d;1d;1d | 27320;83880;109614 | 41680;83880 | - | 27320;83880;109614 | none | - | - |
| 42 | *Pachyseris speciosa* | GRN.pachy.bongaerts | 1594;1716;3827;8454;25710;27080;29720;31200;155200;195300;274600;374400;850600;1205000;1252000;1269000;1370000;1678695 | 1d;1d;1d;1d;1d;2d;2d;2d;2d;2d;2d;2d;2d;2d;2d;2d;2d;2d | 1594;1716;3827;8454;25710;27080;29720;155200;195300;274600;374400;850600;1205000;1678695 | 3827;8454;25710;27080;29720;31200;155200;195300;274600;374400;850600;1205000;1252000;1269000;1370000;1678695 | all_significant | 1594;1716;3827;8454;25710;27080;29720;155200;195300;274600;374400;850600;1205000;1678695 | 3827 | - | - |
| 43 | *Porites lobata* | LB.rivera | 850.3;3275;4249;9990;12390;15120;21200;24030;92190;104 | 1d;2d;2d;2d;2d;2d;2d;2d;2d;2d;2d;2d;2d;1d | 850.3;3275;9990;15120;92190;550800;5 | 3275;4249;9990;92190;104500;550800 | all_significant | 850.3;3275;9990;15120;92190;550800;5 | 3275 | - | - |

| | | | | | | | | | | | |
|---|---|---|---|---|---|---|---|---|---|---|---|
| | | | 500;550800;562700;571800;653683 | | 71800;653683 | | | 71800;653683 | | | |
| 44 | *Oculina patagonica* | leydet | 5800;54200;64350;70160;75840;97890;198600;350000;486200;608500;805617 | 1d;1d;1d;1d;1d;1d;2d;2d;2d;2d;2d | 5800;54200;64350;97890;198600;350000;486200;805617 | 54200;64350;70160;75840;198600;350000;486200;608500;805617 | 11.15 | 5800;54200;64350;97890;198600;350000;486200;805617 | none | - | 14 estimates; Sigma = 9133.25; (1045.97 - 40669.8); Ne = 12602.27; (838.3 - 32353.4); Window = 7482.82 km2; (87.84 - 43608.92); Distance = 406588.14; (198600 - 805617) |
| 45 | *Acropora millepora* | matz | 836000;1288249 | 1d;1d | 68520;249900;605600;836000;1288249 | 836000;1288249 | - | 68520;249900;605600;836000;1288249 | none | 3 estimates; Sigma = 89455.2; (30909.33 - 162920.92); Ne = 9540.5; (3197.6 - 17229.5); Window = 742.98 km; (249.83 - 1288.17); Distance = 1288249; (1288249 - 1288249) | - |
| 46 | *Heliopora coerulea* | moko-no-clones | 1928;21470 | 2d;2d | 41.85;81.5;99.95;225;323.3;433.4;742.3;1122;1928;22852 | 1928;21470 | 0.37 | 41.85;81.5;99.95;225;323.3;433.4;742.3;1122;1928;22852 | 95 | - | 2 estimates; Sigma = 66.39; (9.35 - 123.44); Ne = 54.9; (18.6 - 91.2); Window = 15.85 km2; (0.04 - 31.66); Distance = 21470; (21470 - 21470) |
| 47 | *Pocillopora damicornis* | pdam-alpha.torda | 9.989;24.16;39.57;52.96;72.23;99.97;115.6;143.7;212.9;859.6;999.9;2248;3573;4743;6149;9999 | 2d;2d;2d;2d;2d;2d;2d;2d;2d;2d;2d;2d;2d;2d;2d;2d | 9.989;24.16;39.57;52.96;72.23;99.97;115.6;143.7;212.9;859.6;999.9;2248;3573;4743;6149;9999;20270;34470;99610;438500;697100;1118804 | 9.989;24.16;39.57;52.96;72.23;99.97;115.6;143.7;212.9;859.6;999.9;2248;3573;4743;6149;9999 | - | 9.989;24.16;39.57;52.96;72.23;99.97;115.6;143.7;212.9;859.6;999.9;2248;3573;4743;6149;9999;20270;34470;99610;438500;697100;1118804 | 6 | - | 222 estimates; Sigma = 55.2; (0.1 - 1360.27); Ne = 37.83; (11.1 - 138.6); Window = 0.2 km2; (0 - 8.68); Distance = 1459.68; (9.99 - 9999) |
| 48 | *Pocillopora damicornis* | pdam-beta.torda | 9.966;21.95;34.31;53.56;72.99;99.36;124.2;241.2;699.4;872.1;999.4;1945;3391;4058;4795;9992;12810;16190;17950;19050;46490;445500;447400;450300;457600;464071 | 2d;2d;2d;2d;2d;2d;2d;2d;2d;2d;2d;2d;2d;2d;2d;2d;2d;2d;2d;2d;2d;2d;2d;2d;2d;1d | 4.242;5.286;6.582;21.95;34.31;53.56;72.99;124.2;241.2;699.4;872.1;999.4;1945;3391;4058;9992;17950;19050;46490;445500;464071 | 9.966;21.95;34.31;53.56;72.99;99.36;124.2;241.2;699.4;872.1;999.4;1945;3391;4058;4795;9992;12810;16190;17950;19050;46490;445500;447400;450300;457600;464071 | all_significant | 4.242;5.286;6.582;21.95;34.31;53.56;72.99;124.2;241.2;699.4;872.1;999.4;1945;3391;4058;9992;17950;19050;46490;445500;464071 | 4 | - | - |

| | | | | | | | | | | | |
|---|---|---|---|---|---|---|---|---|---|---|---|
| 49 | *Porites lobata* | PI.rivera | 19800;57780;64680;74570;92190;104500;547000;557000;620100;648079 | 1d;2d;2d;2d;2d;2d;1d;1d;1d;1d | 547000;648079 | 19800;57780;64680;74570;92190 | all_significant | 547000;648079 | none | - | - |
| 50 | *Pocillopora verrucosa* | pver.meziere | 516800;946200;1034000 | 2d;2d;2d | 14.87;38.63;83.56;653.5;891.3;1643;2518;4790;7524;21180;71010;129200;255800;516800;946200;2190362 | 516800;946200;1034000 | all_significant | 14.87;38.63;83.56;653.5;891.3;1643;2518;4790;7524;21180;71010;129200;255800;516800;946200;2190362 | none | - | 11 estimates; Sigma = 30771.85; (1561.1 - 89664.74); Ne = 17216.26; (12921.7 - 23467.7); Window = 155745.59 km2; (303.51 - 507068.62); Distance = 821981.82; (516800 - 1034000) |
| 51 | *Pachyseris speciosa* | RED.pachy.bongaerts | 2336;5733;8454;25710;29500;30910;174100;264400;355700;512600;832200;1062000;1239000;1253000;1389000;1594614 | 1d;1d;1d;1d;2d;2d;2d;2d;2d;2d;2d;2d;2d;2d;2d;2d | 2336;5733;29500;30910;174100;264400;355700;832200;1062000;1594614 | 2336;5733;8454;25710;29500;30910;174100;264400;355700;512600;832200;1062000;1239000;1253000;1389000;1594614 | all_significant | 2336;5733;29500;30910;174100;264400;355700;832200;1062000;1594614 | 174100 | - | 49 estimates; Sigma = 38103.4; (343.77 - 233835.89); Ne = 583.91; (346.2 - 2493.8); Window = 66109.15 km2; (29.5 - 1315902.15); Distance = 793796.33; (2336 - 1594614) |
| 52 | *Pocillopora damicornis* | reef12.gorospe2013 | 2.312;5.782;11 | 2d;2d;2d | 2.312;3.319;4.45;5.782;9.934;11 | 2.312;5.782 | all_significant | 2.312;3.319;4.45;5.782;9.934;11 | 782 | - | - |
| 53 | *Pocillopora damicornis* | reef16.gorospe2013-no-clones | 3.874;5.17;11 | 2d;2d;2d | 3.874;5.17;9.476;11 | 3.874;5.17;11 | - | 3.874;5.17;9.476;11 | none | - | - |
| 54 | *Pocillopora damicornis* | reef19.gorospe2013 | 6.01;10;15.7;23.46;47 | 2d;2d;2d;2d;2d | NA;0.886;4.15;8.809;10;15.7;19.09;23.46;47 | 6.01;10;15.7;23.46;47 | - | 0.886;4.15;8.809;10;15.7;19.09;23.46;47 | 46 | - | - |
| 55 | *Pocillopora damicornis* | reef20.gorospe2013 | 5.587;9.865 | 2d;2d | 3.256;4.344;5.587;9.865 | 5.587;9.865 | 1.19 | 3.256;4.344;5.587;9.865 | none | - | - |
| 56 | *Stephanocoenia intersepta* | sint.bongaerts | 4600;5483;13570 | 1d;1d;2d | 1476;4600;13570;24440;27969 | 4600;5483;13570 | all_significant | 1476;4600;13570;24440;27969 | none | - | 3 estimates; Sigma = 1703.02; (647.66 - 3449.64); Ne = 1665.73; (1085.9 - 2143.6); Window = 161.77 km2; (7.96 - 445.75); Distance = 13570; (13570 - 13570) |
| 57 | *Stylophora pistillata* | spis.meziere | 14.87;28.33;51.31;594.2;653.5;891.2;945.6;1852;2748;3464;4797;7526;14810;16120;18200;21050 | 1d;1d;1d;1d;1d;1d;1d;2d;2d;2d;2d;2d;2d;2d;2d;2d | 14.87;28.33;51.31;594.2;653.5;891.2;1852;2748;3464;4797;7526;18200;72170;266500;680600;1262751 | 14.87;28.33;594.2;891.2;945.6;1852;2748;14810;16120;18200;21050 | - | 14.87;28.33;51.31;594.2;653.5;891.2;1852;2748;3464;4797;7526;18200;72170;266500;680600;1262751 | 1852 | - | 42 estimates; Sigma = 224.31; (16.52 - 1034.89); Ne = 660.13; (113.9 - 2854.8); Window = 5.61 km2; (0 - 33.64); Distance = 5500.44; (594.2 - 21050) |

| | | | | | | | | | | | |
|---|---|---|---|---|---|---|---|---|---|---|---|
| 58 | *Corallium japonicum* | takata | 504.6;757.9;4705;6353;9990 | 2d;2d;2d;2d;2d | 364.2;504.6;757.9;977.3;2228;4705;6353;7565;9990;11190;14420;19506 | 504.6;757.9;4705;6353;9990 | all_significant | 364.2;504.6;757.9;977.3;2228;4705;6353;7565;9990;11190;14420;19506 | 9 | - | 21 estimates; Sigma = 1068.43; (74.57 - 3291.52); Ne = 202.47; (60.9 - 345.1); Window = 11.5 km2; (0.29 - 59.38); Distance = 6382.23; (504.6 - 9990) |
| 59 | *Pocillopora acuta* | torres | 9.999;21.41;28.59;43.5;9471;11440;17960;322325 | 2d;2d;2d;2d;1d;1d;1d;1d | 9.999;21.41;28.59;43.5;9437;9471;316200;322325 | 9.999;21.41;28.59;43.5;9471;11440;322325 | - | 9.999;21.41;28.59;43.5;9437;9471;316200;322325 | 426 | - | - |
| 60 | *Pocillopora damicornis* | vanoppen | 1577;5629;6515;6611 | 1d;2d;2d;2d | 221.8;1577;5629;6611 | 6515;6611 | all_significant | 221.8;1577;5629;6611 | 1577 | - | 1 estimate; Sigma = 138.17; Ne = 52; Window = 0.33 km2; Distance = 6515 |

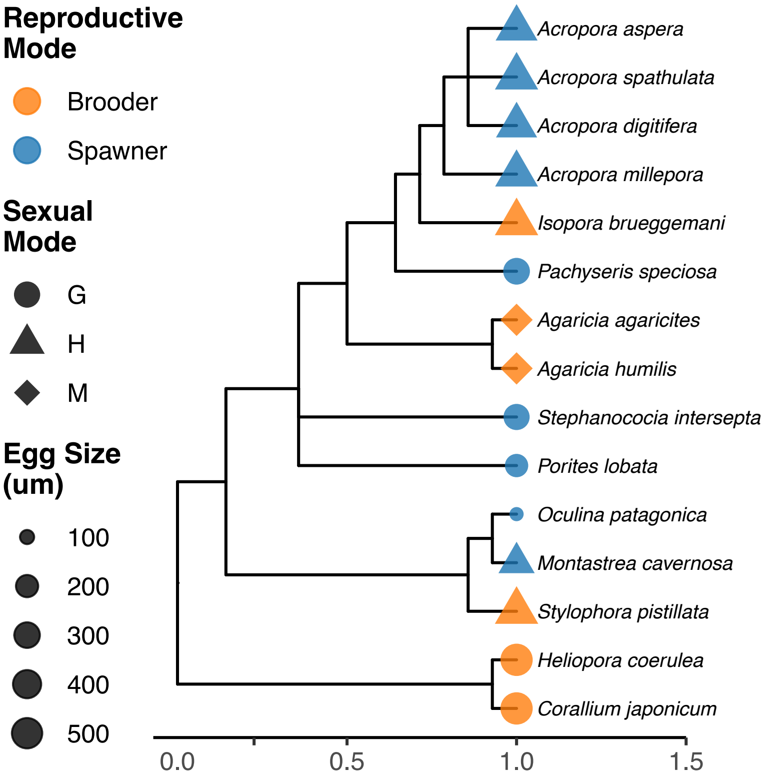


**SF14.** *Phylogenetic tree form the Open Tree of Life used as a random effect covariate in the Bayesian models.*

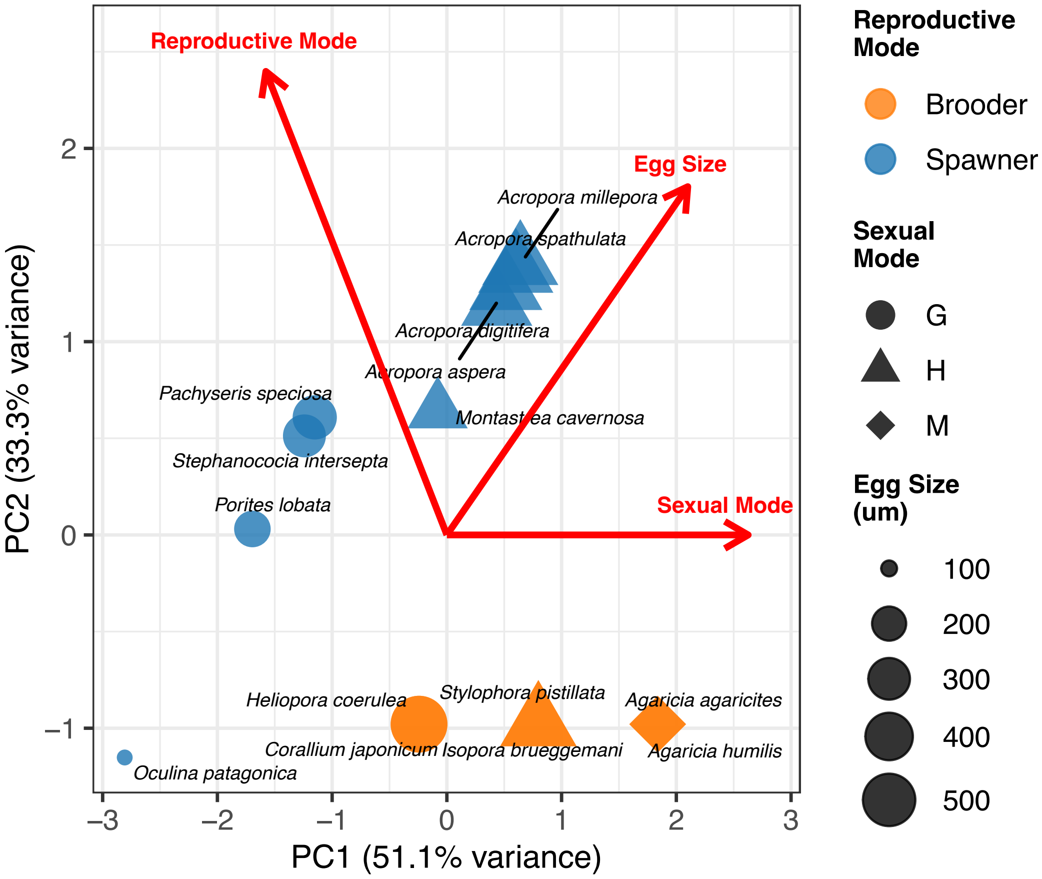


**SF15.** *Principal components analysis of three reproductive traits in corals: egg size, reproductive mode and sexual mode.*

**ST5.** *Results from Phylogenetic Bayesian mixed-effect models. Presented in the table are the estimates and their credible intervals, rhat: representing convergence of Markov chains where values should be close to 1, Phylo $h^2$ representing the proportion of variance explained by phylogenetic effects and the LOOIC: the LOO information criterion where lower values represent better performance (deltaLOOIC >4 deemed different) and if not deemed different then model with lowest number of parameters chosen. Estimates in bold when credible intervals do not overlap 0, for Phylo $h^2$ when there is moderate to high signal and for LOOIC deemed best model.*

| Model | Intercept estimate (95% CI) | Var1 estimate (95% CI) | Var2 estimate (95% CI) | Var3 estimate (95% CI) | Rhat | Phylo $h^2$ | LOOIC | N_species |
|---|---|---|---|---|---|---|---|---|
| 1. Dispersal ~ PC1 + PC2 | **7.01 (5.65, 8.38)** | **PC1: -1.19 (-1.94, -0.43)** | **PC2: 2.47 (1.48, 3.47)** | - | 1 to 1.001 | 0.177 | 63.7 | 15 |
| 2. Ne ~ PC1 + PC2 | **5.74 (4.61, 6.73)** | PC1: -0.53 (-1.12, 0.06) | **PC2: 0.99 (0.20, 1.74)** | - | 1 to 1.001 | 0.135 | 56.6 | 15 |
| 3. Dispersal ~ Nn | 3.24 (-0.88, 7.29) | **Nn: 0.78 (0.11, 1.46)** | - | - | 1 to 1.002 | 0.108 | 110.4 | 21 |
| 4. Dispersal ~ RM | **3.69 (1.66, 5.66)** | **Spawner: 5.38 (2.95, 7.55)** | - | - | 1.026 to 1.028 | **0.272** | 63.9 | 15 |
| 5. Dispersal ~ RM * SM | **4.98 (2.77, 7.18)** | **Spawner: 3.53 (1.04, 6.01)** | H: -0.75 (-3.49, 1.98); M: -2.66 (-5.60, 0.43) | SpawnerH: 1.94 (-1.16, 4.98); SpawnerM: -0.03 (-6.05, 5.92) | 1 | 0.125 | 65.1 | 15 |
| 6. Nn ~ RM | **4.39 (3.15, 5.76)** | **Spawner: 2.35 (0.88, 3.77)** | - | - | 1 to 1.003 | 0.128 | 53.8 | 15 |
| 7. Nn ~ RM * SM | **4.62 (2.72, 6.61)** | Spawner: 1.93 (-0.32, 4.08) | H: 0.17 (-2.33, 2.53); M: -0.86 (-3.59, 1.73) | SpawnerH: 0.02 (-2.73, 2.84); SpawnerM: 0.02 (-5.75, 5.89) | 1 | 0.156 | 58.1 | 15 |
| S1. Spawner: Dispersal ~ Egg Size | 4.74 (-8.66, 18.20) | Egg size: 0.76 (-1.55, 3.06) | - | - | 1.003 to 1.004 | **0.205** | 40.2 | 9 |
| S2. Spawner: Nn ~ Egg Size | 7.17 (-4.31, 19.06) | Egg size: -0.09 (-2.13, 1.88) | - | - | 1.001 | **0.287** | 35.6 | 9 |
| S3. Spawner: Dispersal ~ SM | **8.68 (6.54, 10.83)** | H: 0.91 (-1.56, 3.27) | - | - | 1 to 1.001 | 0.199 | 40.6 | 9 |
| S4. Spawner: Nn ~ SM | **6.68 (4.96, 8.40)** | H: -0.06 (-2.01, 1.82) | - | - | 1 to 1.001 | **0.246** | 34.9 | 9 |
| B1. Brooder: Dispersal ~ SM | **4.38 (1.60, 6.78)** | H: -0.29 (-2.79, 2.59); M: -1.66 (-4.23, 1.36) | - | - | 1.001 | **0.522** | 22.7 | 6 |
| B2. Brooder: Nn ~ SM | **4.41 (2.19, 6.70)** | H: 0.36 (-2.05, 2.71); M: -0.50 (-2.84, 1.97) | - | - | 1 to 1.008 | **0.447** | 21.3 | 6 |

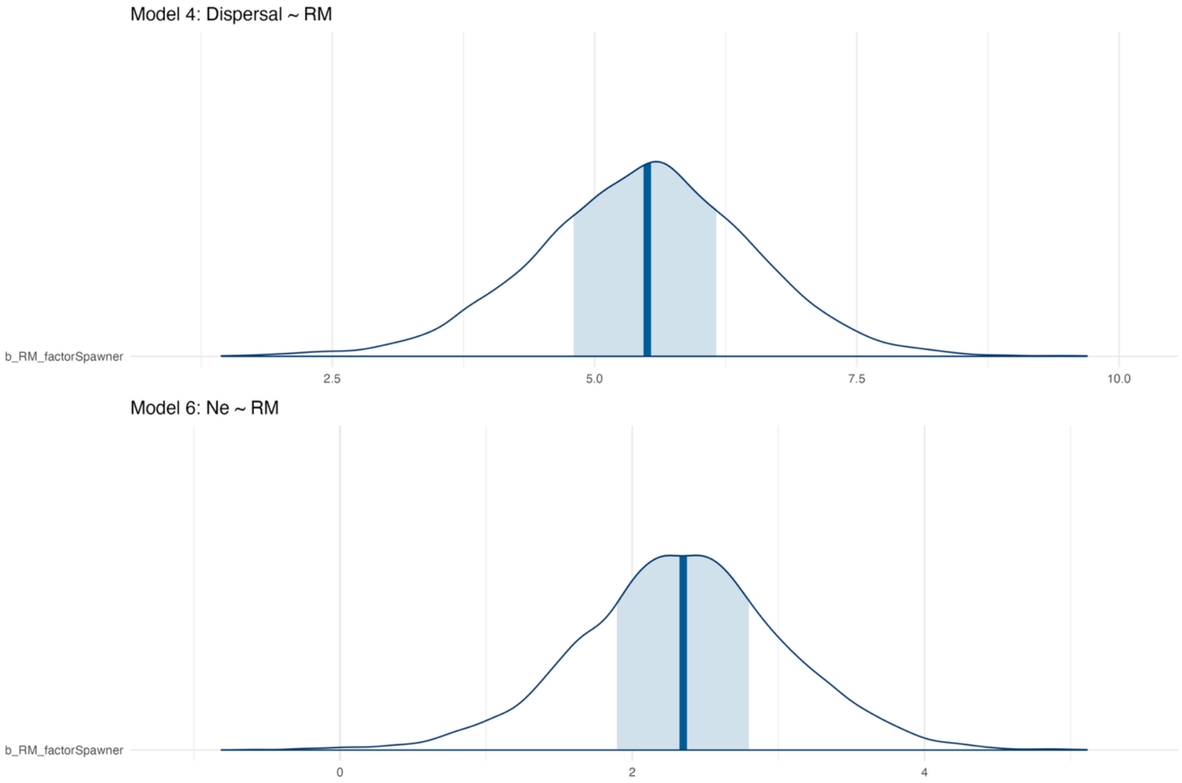



**SF16.** *Posterior distributions for reproductive mode effects on dispersal distance ($\sigma$) and local effective population size (Nn) from the Bayesian Phylogenetic mixed-effect models. Reproductive mode significantly explains variation in both variables as the credible interval do not overlap with 0 and there is a stronger effect on variation in $\sigma$ than Nn.*

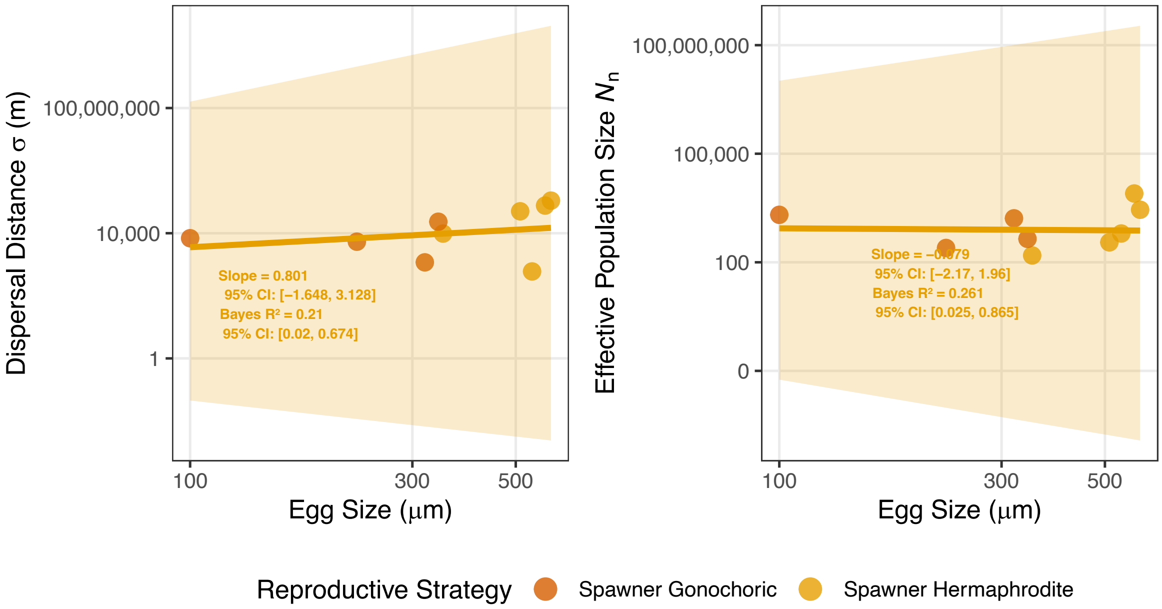



**SF17.** Effect of egg size on dispersal distance and local effective population size in spawners.
